# Event-based multifocal structured illumination microscopy for accelerated low-power fluorescence imaging

**DOI:** 10.64898/2026.12.19.775496

**Authors:** Alexis Kedzia, Rodrigo Meléndez-García, Ecem Aydin, Camille Hourton, Clément Cabriel, Deniz Dalkara, Ignacio Izeddin, Sacha Reichman, Olivier Thouvenin, Kate Grieve, Tual Monfort

## Abstract

Achieving high imaging speed, low excitation energy, and optical sectioning simultaneously remains a major challenge in fluorescence microscopy of living biological systems. Here, we introduce event-based multifocal structured illumination microscopy (EMSIM), which exploits the intrinsic spatiotemporal sparsity of scanned fluorescence signals by asynchronously detecting local changes in intensity. By combining approximately 3,600 simultaneously scanned excitation foci with event-based detection, EMSIM achieves structural fidelity comparable to that of conventional multifocal structured illumination microscopy (MSIM) at an eightfold higher scanning frequency for an excitation power of 31.9 nW per focus, thereby reducing the excitation energy per reconstructed image by a factor of eight. Cellular structures remain clearly distinguishable at a scanning frequency of 1.6 kHz (4 reconstructed images per second) with only 31.9 nW of excitation power per focus, corresponding to 20.0 pJ per focus per scanning position and a spatially averaged radiant exposure of 25.2 mJ cm^−2^ per reconstructed image. Despite the intrinsically nonlinear detection principle of event cameras, EMSIM maintains approximately proportional fluorescence intensity responses under low-power, high-speed acquisition conditions, together with sustained pixel-wise intensity fidelity. Event-based acquisition additionally reduces data volume by up to 33-fold relative to frame-based acquisition. By retaining computational optical sectioning capabilities, EMSIM enables the visualization of individual cellular structures within densely structured, living human retinal organoids over an axial range of 100 *µ*m. EMSIM opens new possibilities for high-speed, low-excitation-energy, and longitudinal fluorescence imaging of living biological specimens.

## 1. Introduction

Fluorescence microscopy has become an essential and ubiquitous tool in the life sciences for investigating biological structures and processes. However, combining high imaging speeds, high spatial resolution, and optical sectioning with low excitation energy remains a major challenge [1–3]. This becomes particularly critical when imaging living specimens, where repeated light exposure can induce photobleaching and phototoxicity, compromising both image quality and biological integrity [4–6].

Wide-field fluorescence microscopy enables parallelized detection over large fields of view at relatively low excitation irradiances, but lacks intrinsic optical sectioning, limiting image contrast in thick biological specimens [1, 7]. Conversely, point-scanning confocal microscopy provides optical sectioning and improved spatial resolution through localized excitation and spatially filtered detection, at the expense of sequential acquisition and typically high local excitation irradiances [1, 6]. Spinning-disk confocal microscopy (SDCM) partially overcomes these limitations by simultaneously scanning multiple excitation foci and corresponding detection pinholes, enabling high imaging rates while allowing lower local excitation irradiances [2, 7, 8]. Optical sectioning is performed directly through physical pinholes, allowing fluorescence from multiple scanning positions to be integrated within a single camera exposure.

An alternative strategy for combining optical sectioning with parallelized detection is light-sheet fluorescence microscopy (LSFM), which restricts excitation to a thin plane, thereby reducing out-of-focus excitation and potentially limiting photobleaching and phototoxicity [9–11]. Although particularly well suited to transparent or weakly scattering specimens, such as zebrafish embryos and larvae [12], as well as optically cleared tissues [13], conventional LSFM faces challenges when imaging optically thick, heterogeneous specimens. In particular, scattering can distort and broaden the excitation sheet, compromising its optical sectioning and selective illumination capabilities [11, 14]. These challenges are especially relevant for intact, three-dimensional human retinal organoids, where optical scattering and out-of-focus fluorescence complicate the visualization of internal cellular structures [15].

Multifocal structured illumination microscopy (MSIM) combines the parallelized excitation geometry of SDCM with computational image formation. An array of excitation foci is scanned across the sample while fluorescence is recorded by a two-dimensional detector [16]. Unlike conventional SDCM, in which spatial filtering is performed optically through physical pinholes, MSIM retains the spatial distribution of fluorescence around individual excitation foci. This enables computational pinholing for optical sectioning, as well as pixel reassignment and deconvolution for up to a twofold improvement in lateral resolution compared with conventional wide-field microscopy [16, 17].

This computational flexibility, however, comes at the expense of increased detector readout requirements. Conventional MSIM relies on full-frame detection [Fig. 1(a–c)], with one camera frame acquired per excitation-pattern position at a scanning frequency *f*_scan_. Although only a small fraction of detector pixels contributes to the computationally sectioned image at each scanning position, the entire detection field must be read out. This imposes a minimum frame period determined by the sensor architecture, the number of pixels to be digitized, and the bit depth. For acquisitions with a non-integrating readout and synchronization overhead *T*_dead_, the effective exposure time is given by *T*_exp_ = 1*/f*_scan_ −*T*_dead_. As the scanning frequency increases, this overhead occupies an increasingly large fraction of the scanning period, leading to a disproportionate reduction in effective exposure time and detected fluorescence signal. Maintaining a constant detected fluorescence signal therefore requires an increase in excitation power beyond that dictated by the scanning frequency alone (Supplementary Note 1).

**Figure 1:**
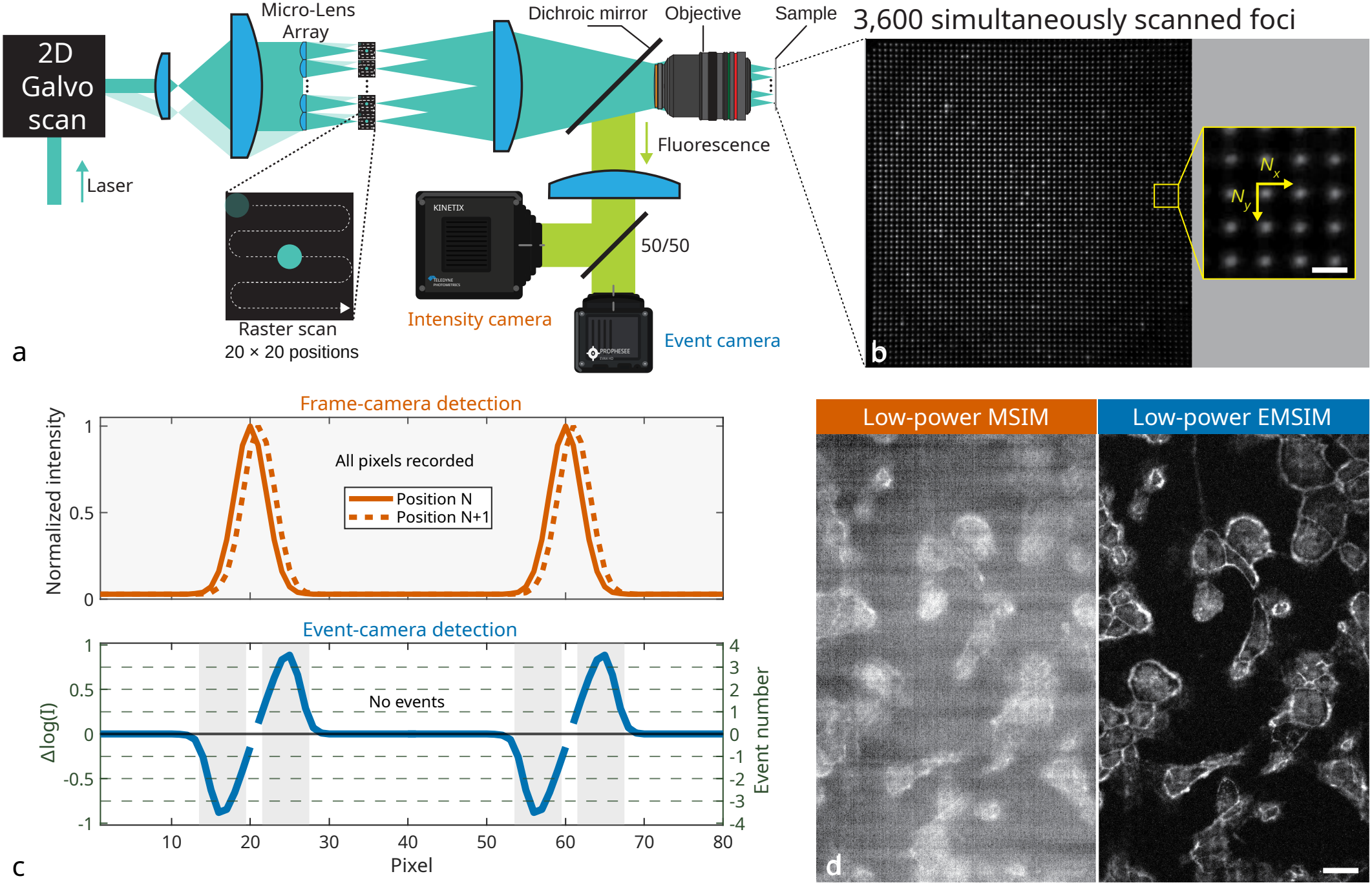
Principle of event-based multifocal structured illumination microscopy (EMSIM). (**a**) Schematic of the imaging system. A microlens array generates approximately 3,600 excitation foci that are simultaneously raster-scanned across the sample using two galvanometric mirrors and a microscope objective. Each reconstructed image comprises a 20× 20 raster-scanning sequence (*N*_*x*_ = *N*_*y*_ = 20), corresponding to 400 successive scanning positions. Fluorescence collected by the objective is separated from the excitation light by a dichroic mirror, split by a 50:50 beamsplitter, and recorded simultaneously using a conventional frame-based intensity camera (MSIM) and an asynchronous event camera (EMSIM). (**b**) Representative multifocal illumination pattern recorded on a homogeneous fluorescent layer. The magnified inset illustrates the two scanning directions, with *N*_*x*_ and *N*_*y*_ denoting the number of scanning positions along each axis between adjacent excitation foci. (**c**) Comparison of frame- and event-based detection during translation of the multifocal excitation pattern. The two intensity peaks represent two adjacent excitation foci along one scanning direction. Solid and dashed orange curves represent their fluorescence intensity distributions at two successive scanning positions (*N* and *N* + 1), respectively. A frame camera records the complete intensity distribution at each scanning position (top), whereas an event camera responds asynchronously to local changes in logarithmic intensity induced by the translation of the excitation pattern (bottom). Positive and negative events are generated when the corresponding contrast threshold is crossed. Shaded regions indicate pixels generating at least one event, illustrating the spatial sparsity of event-based detection compared with full-frame acquisition. (**d**) Representative fluorescence images of fixed human induced pluripotent stem cell (hiPSC)-derived retinal pigment epithelial cells (hiRPE), with F-actin labelled using Alexa Fluor 488 Phalloidin, acquired using conventional MSIM and EMSIM at an excitation power of approximately 12.8 nW per focus and a scanning frequency of 100 Hz, corresponding to a spatially averaged radiant exposure of 161 mJ cm^−2^ per reconstructed image. The MSIM image was reconstructed from integrated fluorescence intensities, whereas the EMSIM image was reconstructed from accumulated positive-event counts. The sCMOS camera was operated in its 16-bit Dynamic Range mode using a 2400 ×2400 pixel acquisition format. The displayed images correspond to cropped regions of the reconstructed field of view. Event-based detection preserves cellular structural information under low-power acquisition conditions where conventional frame-based detection becomes strongly noise-limited. Scale bars: 5.6 *µ*m (**b**, inset) and 17 *µ*m (**d**).

Event cameras offer a fundamentally different detection paradigm, in which individual pixels asynchronously report positive or negative changes in logarithmic intensity whenever an adjustable contrast threshold is crossed [18]. This logarithmic encoding provides a wide dynamic range (typically ∼120 dB) and makes event generation sensitive to relative intensity variations. This detection paradigm enables high temporal resolution and sparse data acquisition when intensity changes are spatially localized. Event-based detection has recently been introduced into fluorescence microscopy for single-molecule localization [19, 20] and kilohertz-rate three-dimensional Fourier light-field imaging [21].

Raster-scanned multifocal excitation is particularly well suited to event-based fluorescence detection. Translation of the excitation pattern induces localized fluorescence intensity variations at predictable detector positions, generating spatially sparse events [Fig. 1(c)]. By asynchronously recording these localized variations without requiring synchronous frame readout at each scanning position, event-based detection could overcome the readout-related limitations of conventional MSIM, particularly at high scanning frequencies and low excitation powers.

However, unlike conventional MSIM, event-based image reconstruction relies on accumulated event counts rather than directly integrated fluorescence intensities. The nonlinear, threshold-dependent response of event cameras raises two distinct questions for quantitative fluorescence imaging: whether relative fluorescence intensities can be preserved within a reconstructed image, and whether fluorescence signals acquired at different scanning frequencies can be recovered on a common intensity scale. Addressing these questions requires distinguishing the proportionality of the reconstructed intensity response and its local intensity fidelity from the frequency dependence of its overall amplitude.

Here, we introduce event-based multifocal structured illumination microscopy (EMSIM), combining approximately 3,600 simultaneously scanned excitation foci with asynchronous fluorescence detection (Fig. 1). We demonstrate that EMSIM preserves cellular structural information at substantially higher scanning frequencies than conventional MSIM for the same excitation power per focus, thereby reducing the excitation energy per reconstructed image. We further identify acquisition conditions under which EMSIM preserves approximately proportional fluorescence intensity responses and sustained pixel-wise intensity fidelity, despite the intrinsically nonlinear detection principle of event cameras. Under these conditions, we investigate the predictability and correction of the frequency-dependent gain of the reconstructed fluorescence signal. EMSIM additionally reduces data volume relative to frame-based acquisition while retaining the computational optical sectioning capabilities of MSIM, enabling three-dimensional fluorescence imaging of living human retinal organoids.

## 2. Results

To evaluate the performance of EMSIM, we implemented simultaneous fluorescence detection using a Kinetix scientific CMOS (sCMOS) camera and a Prophesee EVK4 event camera, with the emitted fluorescence split between the two detectors by a 50:50 beam splitter [Fig. 1(a)]. This configuration enabled a direct comparison of frame-based and event-based detection of the same sample under identical excitation powers, scanning frequencies, and biological conditions.

### 2.1. Event-based detection extends the low-power, high-speed imaging regime

We first investigated the ability of EMSIM to preserve cellular structures under decreasing excitation powers and increasing scanning frequencies. Fixed human iPSC-derived Müller glial cells (hiMGCs), with F-actin labelled using Alexa Fluor 488 Phalloidin, were imaged simultaneously using conventional MSIM and EMSIM at scanning frequencies of 200, 700, 1,400, and 1,600 Hz, and mean excitation powers per focus of 256, 31.9, and 8.94 nW (Fig. 2). Throughout this work, the scanning frequency is defined as the number of scanning positions addressed per second. Each reconstructed image comprised a 20 ×20 raster-scanning sequence (400 scanning positions), resulting in nominal imaging rates of 0.5, 1.75, 3.5, and 4 frames s^−1^, respectively. The comparative acquisitions were performed on the same cellular field of view, using an identical pixel format of 1280× 720 for both detectors, with the sCMOS camera operated in its 8-bit high-speed mode.

**Figure 2:**
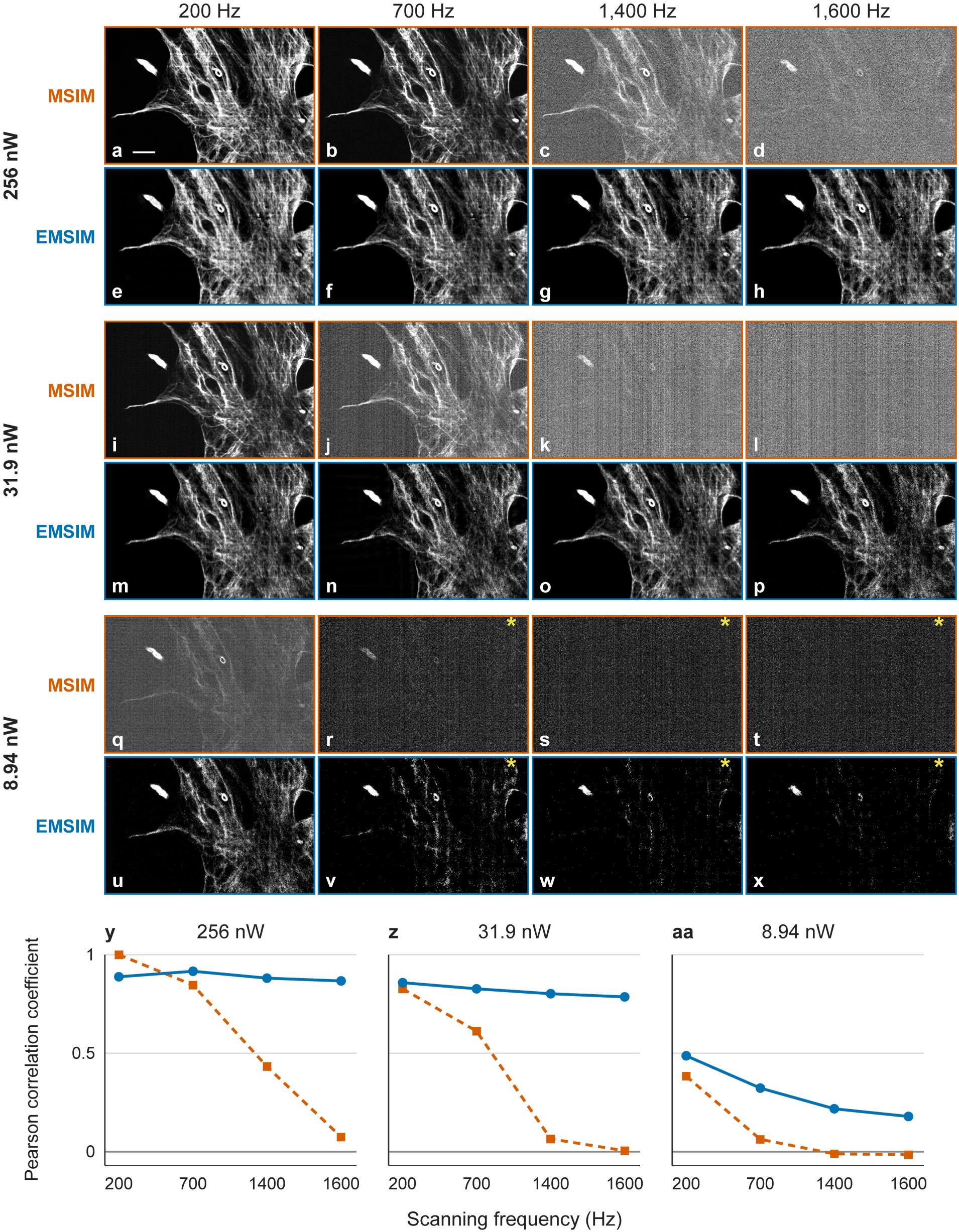
Comparison of conventional MSIM and EMSIM at different excitation powers and scanning frequencies. Fluorescence images of fixed human iPSC-derived Müller glial cells (hiMGCs), with F-actin labelled using Alexa Fluor 488 Phalloidin, acquired simultaneously using conventional MSIM (orange) and EMSIM (blue). Columns correspond to scanning frequencies of 200, 700, 1,400, and 1,600 Hz, equivalent to nominal reconstructed imaging rates of 0.5, 1.75, 3.5, and 4 frames s^−1^, respectively. **(a–h)** Reconstructions at 256 nW per focus, corresponding to spatially averaged radiant exposures per reconstructed image of 1,613, 461, 230, and 202 mJ cm^−2^, respectively. **(i–p)** Reconstructions at 31.9 nW per focus, corresponding to radiant exposures of 202, 57.6, 28.8, and 25.2 mJ cm^−2^, respectively. **(q–x)** Reconstructions at 8.94 nW per focus, corresponding to radiant exposures of 56.4, 16.1, 8.06, and 7.05 mJ cm^−2^, respectively. Yellow asterisks indicate images displayed with adjusted intensity ranges to visualize weak cellular structures. **(y,z,aa)** Pearson correlation coefficients calculated against a common conventional MSIM reference acquired at 256 nW per focus and 200 Hz. Blue solid curves with circular markers represent EMSIM, and orange dashed curves with square markers represent conventional MSIM. Correlations were calculated from spatially registered images within an identical cellular mask, without additional spatial filtering or display contrast adjustments. All acquisitions were performed on the same cellular field of view. Scale bar: 10 *µ*m.

Structural fidelity was quantified using the Pearson correlation coefficient (PCC) between each reconstructed image and a common high-quality conventional MSIM reference acquired at 256 nW per focus and 200 Hz [Fig. 2(a)]. Insensitive to global intensity offsets and positive intensity scaling, PCC enables direct comparison of spatial intensity distributions across both detection modalities despite differences in signal amplitude [22]. Conventional background-based signal-to-noise ratio (SNR) metrics were not used because threshold-based event detection suppresses background fluctuations, leading to artificially inflated SNR estimates that do not necessarily reflect the preservation of cellular fluorescence information. All comparisons were performed on spatially registered images within an identical cellular mask (Methods).

The conventional MSIM reference provides a common basis for comparing structural fidelity across both detection modalities. Although this choice may favor conventional MSIM, the reported PCC values quantify structural correspondence to the common reference rather than absolute image quality.

At the highest excitation power (256 nW per focus), both detection modalities resolved cellular structures at 200 Hz [Fig. 2(a,e)]. Increasing the scanning frequency progressively degraded conventional MSIM images, with the PCC decreasing to 0.432 at 1,400 Hz and 0.075 at 1,600 Hz, where the reconstructed image became dominated by noise [Fig. 2(a–d,y)]. In contrast, EMSIM preserved recognizable cellular structures at all tested frequencies, maintaining PCC values between 0.867 and 0.916 [Fig. 2(e– h,y)].

Reducing the excitation power to 31.9 nW per focus further accentuated these differences. For conventional MSIM, the PCC decreased from 0.827 at 200 Hz to 0.065 at 1,400 Hz and approached zero at 1,600 Hz. In contrast, EMSIM preserved clearly recognizable cellular structures, with PCC values of 0.802 and 0.786 at 1,400 and 1,600 Hz, respectively [Fig. 2(i–p,z)].

At the lowest excitation power (8.94 nW per focus), structural fidelity decreased for both modalities, although EMSIM consistently maintained higher PCC values. Despite the sub-10-nW excitation power per focus, EMSIM retained recognizable cellular features at scanning frequencies up to 700 Hz, whereas conventional MSIM images became strongly noise-dominated [Fig. 2(q–x,aa)]. At higher scanning frequencies, some cellular features remained visible after adjusting the display intensity range, without modifying the images used for quantitative analysis.

At 31.9 nW per focus, EMSIM achieved comparable structural fidelity at 1,600 Hz to that obtained with conventional MSIM at 200 Hz (PCC values of 0.786 and 0.827, respectively). At constant excitation power, this eightfold increase in imaging rate, from 0.5 to 4 frames s^−1^, reduces the spatially averaged radiant exposure per reconstructed image from 202 to 25.2 mJ cm^−2^, corresponding to an excitation energy of only 20.0 pJ per focus per scanning position at 1,600 Hz.

Complementary comparisons can be made under approximately matched excitation energies per scanning position. Conventional MSIM at 31.9 nW per focus and 200 Hz and EMSIM at 256 nW per focus and 1,600 Hz both correspond to approximately 160 pJ per focus per scanning position. Despite the comparable nominal excitation energy per reconstructed image, EMSIM preserves cellular structures at an eightfold higher imaging rate [Fig. 2(h,i)]. Similarly, conventional MSIM at 8.94 nW per focus and 200 Hz and EMSIM at 31.9 nW per focus and 700 Hz correspond to approximately 45 pJ per focus per scanning position, while differing in imaging rate by a factor of 3.5 [Fig. 2(n,q)]. In both comparisons, EMSIM achieves comparable or higher structural fidelity at higher imaging rates and comparable nominal excitation energies, although the instantaneous excitation irradiances differ.

The degradation of conventional MSIM at high scanning frequencies is consistent with the reduction in integration time and the acquisition constraints associated with synchronized full-frame detection. The reported performance differences therefore apply to the investigated detector configuration and acquisition mode.

The galvanometric scanning system set the maximum scanning frequency investigated in this study.

In addition to the improvement in high-speed imaging performance, event-based detection substantially reduced data volume relative to frame-based acquisition. Across the 12 investigated acquisition conditions, the estimated data volume reduction factors ranged from 3.9 to 33.5 (Supplementary Note 2, Supplementary Table S4). The reduction increased with scanning frequency, with comparatively little dependence on excitation power over the investigated range. At 31.9 nW per focus and 1,600 Hz, the MSIM data volume was 369 MB per complete scanning sequence, compared with a recorded EMSIM data volume of 11 MB.

### 2.2. Quantitative imaging performance of EMSIM

Preserving structural fidelity does not necessarily imply preserving quantitative fluorescence information, particularly given the intrinsically nonlinear detection principle of event cameras. We therefore investigated two complementary aspects of quantitative imaging: the preservation of relative fluorescence intensities within individual images and the recovery of consistent fluorescence intensities across acquisitions performed at different scanning frequencies. These two aspects were investigated through intensity proportionality, pixel-wise intensity fidelity, signal retention, and frequency-dependent intensity correction (Fig. 3).

**Figure 3:**
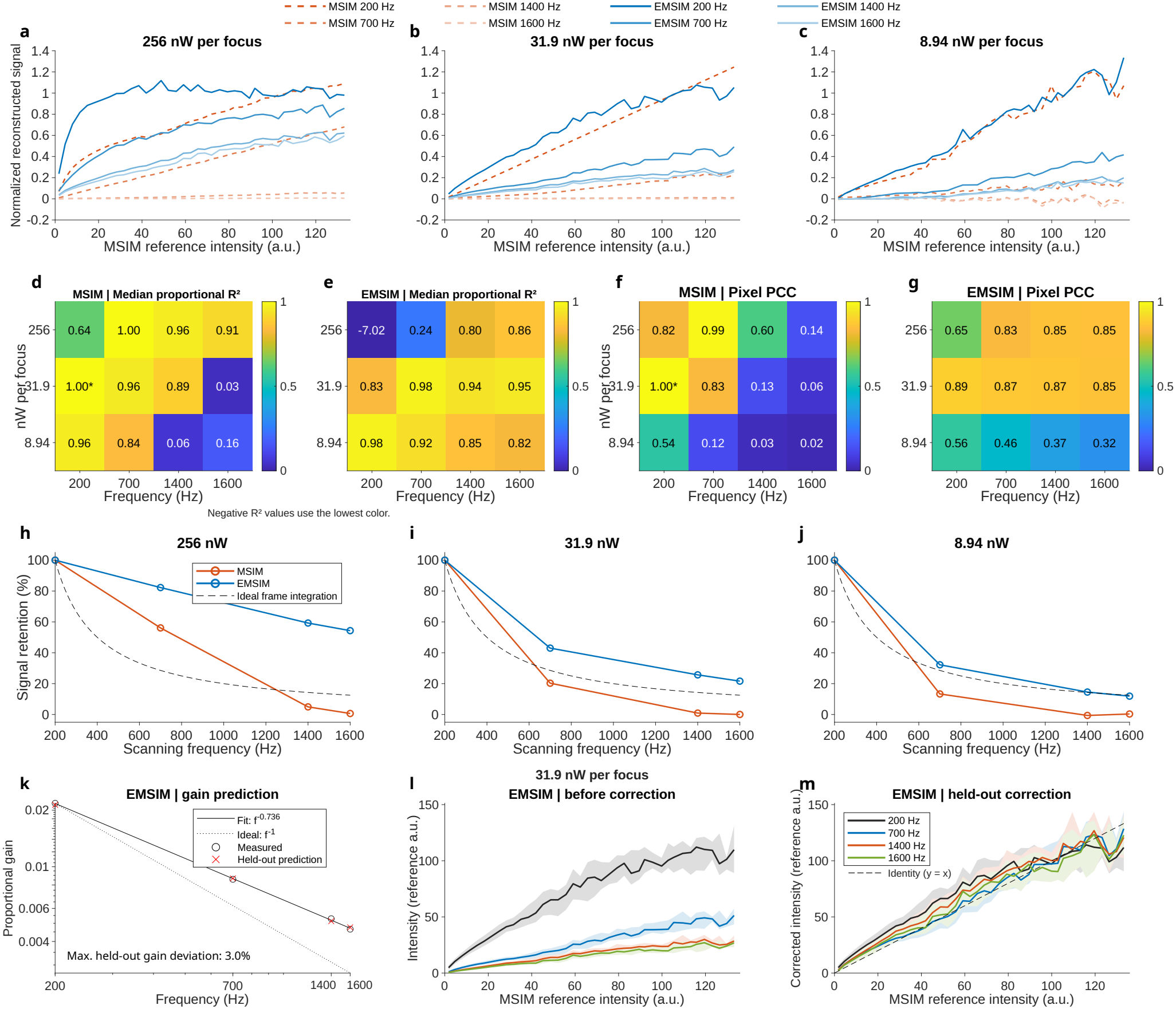
Characterization of fluorescence intensity proportionality, signal retention, and frequency-dependent intensity correction in MSIM and EMSIM. (**a–c**) Median reconstructed fluorescence intensity as a function of the MSIM reference intensity for three excitation powers per focus (256, 31.9, and 8.94 nW) and four scanning frequencies (200, 700, 1,400, and 1,600 Hz). Solid blue and dashed orange curves represent EMSIM and MSIM, respectively, with progressively lighter shades indicating increasing scanning frequencies. For each modality and excitation power, reconstructed intensities are normalized using the corresponding 200 Hz acquisition. (**d,e**) Coefficient of determination (*R*^2^) of a proportional fit to the median intensity response for MSIM and EMSIM, respectively. Negative *R*^2^ values are displayed using the lowest color of the color scale. (**f,g**) Pixel-wise Pearson correlation coefficient (PCC) between the reconstructed images and the common MSIM reference, providing a complementary assessment of local intensity fidelity. The asterisk identifies the MSIM reference acquisition compared with itself, for which unity is obtained by definition. (**h–j**) Relative signal retention as a function of scanning frequency, normalized to the corresponding 200 Hz acquisition for each modality and excitation power. The dashed black curve represents ideal frame-based temporal integration, scaling as *f*_0_*/f*_scan_, where *f*_0_ = 200 Hz. (**k–m**) Frequency-dependent intensity correction for EMSIM at 31.9 nW per focus. (**k**) Measured proportional gains, empirical power-law fit 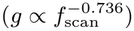, and predictions obtained by leaving out one scanning frequency at a time. The maximum relative deviation between measured and held-out predicted gains is approximately 3.0%. This deviation characterizes the prediction of the overall proportional gain rather than individual pixel intensities. The dotted line represents the inverse-frequency dependence expected for ideal temporal integration. (**l,m**) Median intensity responses before and after frequency-dependent correction, respectively. For each frequency, the correction is performed using the gain predicted from the three remaining frequencies. Shaded regions indicate the interquartile range, and the dashed line in (**m**) represents the identity relationship. All measurements were obtained from the same field of view of fixed human iPSC-derived Müller glial cells (hiMGCs), with F-actin labelled using Alexa Fluor 488 Phalloidin. The MSIM acquisition at 31.9 nW per focus and 200 Hz served as the common intensity reference (see Supplementary Note 2 and Supplementary Fig. S2 for the justification of this reference selection).

To assess within-image intensity fidelity, pixels within a cellular mask were grouped into 40 equally spaced intensity intervals according to their values in a common MSIM reference image acquired at 31.9 nW per focus and 200 Hz. For each interval, the median reconstructed signal was calculated from the spatially corresponding pixels in each acquisition. This intermediate-power reference was preferred over the higher-power reference used to assess structural fidelity in Fig. 2, as the latter exhibited a pronounced compressive intensity response relative to the intermediate-power acquisition (Supplementary Note 2, Supplementary Fig. S2). The resulting intensity-response curves were normalized to the corresponding acquisition at 200 Hz, independently for each detection modality and excitation power [Fig. 3(a–c); Methods and Supplementary Note 2].

Preservation of relative fluorescence intensities requires a proportional rather than merely affine relationship between the reconstructed signal and the reference fluorescence intensity, after appropriate background subtraction. We therefore quantified intensity proportionality using the coefficient of determination (*R*^2^) of a linear fit constrained to pass through the origin [Fig. 3(d,e)]. To complement this analysis and account for local intensity fluctuations that may be concealed by intensity binning, we additionally evaluated the pixel-wise Pearson correlation coefficient (PCC) with respect to the common MSIM reference [Fig. 3(f,g)]. The reference acquisition compared with itself yields unity by definition and therefore does not constitute an independent assessment of intensity fidelity. As in the structural fidelity analysis, the use of an MSIM reference may introduce a modality-dependent bias.

At 256 nW per focus and 200 Hz, EMSIM exhibited a strongly compressive intensity response, with higher differential gain at weak fluorescence intensities and progressive compression of brighter structures. This behavior is consistent with the intrinsic logarithmic intensity encoding of event-based detectors, which leads to a progressive decrease in differential sensitivity as fluorescence intensity increases. The response progressively approached proportionality as the scanning frequency increased, with the proportional *R*^2^ increasing from −7.02 at 200 Hz to 0.857 at 1,600 Hz. Negative *R*^2^ values indicate that the proportional model provides a poorer fit than a constant-mean predictor. Concurrently, the pixel-wise PCC increased from 0.649 to 0.848. These observations indicate that increasing the scanning frequency can improve relative intensity fidelity in EMSIM under conditions where the response is initially compressive.

At 31.9 nW per focus, EMSIM exhibited an approximately proportional intensity response across the investigated frequency range, with proportional *R*^2^ values of 0.832, 0.976, 0.935, and 0.952 at 200, 700, 1,400, and 1,600 Hz, respectively. Importantly, the pixel-wise PCC remained between 0.854 and 0.889 across all four scanning frequencies, indicating that the preservation of the median intensity response was accompanied by sustained local intensity fidelity.

Under identical excitation conditions, conventional MSIM exhibited a pronounced degradation in pixel-wise intensity fidelity as the scanning frequency increased, with PCC values decreasing to 0.126 and 0.056 at 1,400 and 1,600 Hz, respectively. Notably, at 1,400 Hz, the proportional *R*^2^ remained relatively high (0.887) despite the substantial loss of pixel-wise correlation, illustrating the limitations of assessing quantitative imaging performance solely from spatially aggregated intensity responses.

At the lowest excitation power of 8.94 nW per focus, EMSIM maintained an approximately proportional median intensity response up to 1,600 Hz (*R*^2^ = 0.822). However, the corresponding pixel-wise PCC decreased from 0.557 at 200 Hz to 0.322 at 1,600 Hz, indicating that proportionality of the median response alone does not ensure accurate recovery of local fluorescence intensities under strongly signal-limited conditions.

Preservation of relative fluorescence intensities within an image does not establish intensity consistency between acquisitions. Indeed, a proportional intensity response can be preserved despite substantial variations in its overall amplitude.

We therefore first characterized the frequency dependence of the reconstructed signal through relative signal retention, *S*(*f* ), defined as the median reconstructed signal evaluated at a fixed reference intensity, expressed as a percentage of the corresponding signal at *f*_0_ = 200 Hz for the same excitation power and detection modality [Fig. 3(h–j); Methods and Supplementary Note 2]. By definition, *S*(*f*_0_) = 100% for each detection modality and excitation power.

For an ideal linear integrating detector, assuming constant incident photon flux and negligible acquisition dead time, the recorded signal is expected to scale inversely with the scanning frequency:

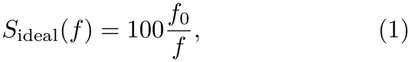

where signal retention is expressed as a percentage. In practice, frame readout and synchronization constraints can further reduce the fraction of incident fluorescence effectively integrated by the detector (Supplementary Note 1). For event-based detection, however, the reconstructed signal originates from local intensity variations rather than direct temporal integration of the incident photon flux. The inverse-frequency dependence therefore provides a reference for comparing signal scaling, rather than a criterion for quantitative imaging or photon detection efficiency.

At 1,600 Hz, conventional MSIM retained less than 1% of its reconstructed signal at 200 Hz across the three investigated excitation powers. In contrast, EMSIM retained 54.3%, 21.6%, and 11.9% of its initial signal at 256, 31.9, and 8.94 nW per focus, respectively. For comparison, ideal temporal integration would yield a signal retention of 12.5% at this scanning frequency.

At the intermediate excitation power of 31.9 nW per focus, the comparatively slow decrease in EMSIM signal amplitude was accompanied by sustained intensity proportionality and pixel-wise intensity fidelity. This combination motivated further investigation of whether the frequency dependence of the reconstructed signal could be predicted and corrected.

To investigate across-acquisition intensity consistency, we evaluated whether fluorescence intensities acquired at different scanning frequencies could be recovered on a common intensity scale using a frequency-dependent gain correction.

At 31.9 nW per focus, the approximately proportional median EMSIM intensity responses motivated the following intensity model:

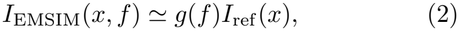

where *I*_ref_(*x*) denotes the reference fluorescence intensity at position *x*, and *g*(*f* ) represents the frequency-dependent proportional gain estimated from the median intensity-response curves. This model describes the overall intensity response and does not imply exact proportionality at every individual pixel.

The frequency dependence of this gain was described using an empirical power-law model:

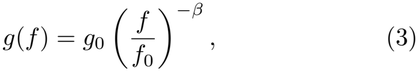

where *g*_0_ is the fitted gain at the reference frequency *f*_0_ = 200 Hz and *β* characterizes the frequency dependence of the reconstructed signal.

For EMSIM, the fitted exponent was *β* = 0.736, indicating a slower decrease in proportional gain than the inverse-frequency dependence (*β* = 1) expected for ideal temporal integration [Fig. 3(k)].

To assess the predictive capability of this model, we performed a leave-one-frequency-out analysis, in which the gain at each scanning frequency was predicted using only the three remaining frequencies. The maximum relative deviation between the measured and predicted gains was approximately 3.0% across the four investigated frequencies. This deviation characterizes the prediction accuracy of the overall proportional gain within the investigated field of view, rather than the recovery accuracy of individual fluorescence intensities.

The reconstructed intensities were subsequently corrected using

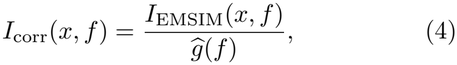

where *ĝ* (*f* ) is the gain predicted without including the acquisition at frequency *f* in the model fit.

Before correction, the median intensity responses exhibited substantial differences in amplitude across scanning frequencies [Fig. 3(l)]. After correction, the four response curves largely converged toward a common intensity relationship [Fig. 3(m)]. The normalized root-mean-square error of the corrected median responses relative to the MSIM reference ranged from 7.5% to 17.3%.

Complementary analyses based on pixel-wise gain estimation supported the possibility of frequency-dependent intensity correction, although larger residual errors were observed at the individual pixel level (Supplementary Note 2). In contrast, applying an analogous empirical correction to conventional MSIM did not recover consistent intensity responses across the investigated frequency range, particularly under conditions where local fluorescence information was strongly degraded.

These results demonstrate that, within the investigated field of view and at 31.9 nW per focus, EMSIM combines sustained relative intensity fidelity with a predictable frequency-dependent gain. Although this does not establish absolute radiometric accuracy or a calibration transferable across specimens and excitation powers, it supports the feasibility of preserving relative fluorescence intensities within individual images and recovering consistent intensities across acquisitions under the investigated conditions.

At this excitation power, EMSIM maintained an approximately proportional intensity response and substantial pixel-wise intensity fidelity up to 1,600 Hz, corresponding to four reconstructed images per second and a nominal excitation energy of only 20.0 pJ per focus per scanning position.

### 2.3. Optical sectioning and three-dimensional imaging of retinal organoids

Event-based fluorescence detection remains compatible with digital pinholing, pixel reassignment, and Richardson–Lucy deconvolution, as demonstrated using fluorescent beads (Supplementary Note 3). To assess whether these reconstruction capabilities translate into effective optical sectioning in scattering biological specimens, we imaged living 200-day-old human retinal organoids expressing membrane-targeted GFP in photoreceptors. Throughout image acquisition, the organoids were maintained at 37 °C and 95% relative humidity in a stage-top incubator (Okolab, Italy) using CO_2_-independent culture medium (Methods).

Acquisition parameters were selected to ensure sufficient signal quality with conventional MSIM, allowing a direct comparison of optical sectioning between the two detection modalities under identical excitation and scanning conditions.

At an excitation power of approximately 37.6 nW per focus and a scanning frequency of 100 Hz, both EMSIM and conventional MSIM resolved individual cellular membranes at an imaging depth of 20 µm, whereas out-of-focus fluorescence reduced their visibility in wide-field images [Fig. 4(a–l)]. At 40 µm, cellular boundaries were largely obscured in wide-field images but remained recognizable with both MSIM modalities [Fig. 4(m–x)]. The corresponding orthogonal views illustrate the suppression of out-of-focus fluorescence associated with computational pinholing.

**Figure 4:**
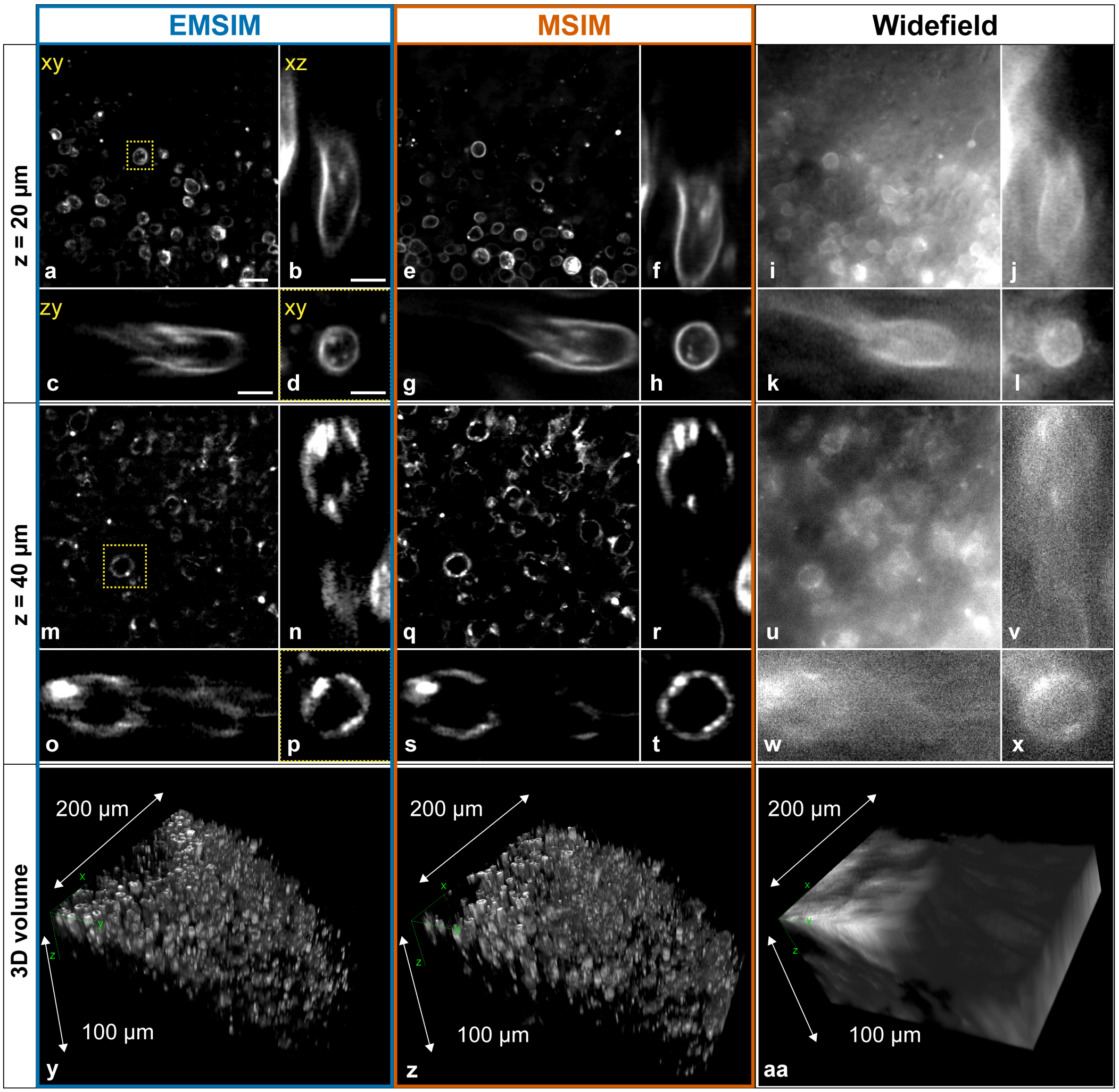
Optical sectioning and three-dimensional fluorescence imaging of living retinal organoids using EMSIM, conventional MSIM, and wide-field fluorescence microscopy. Fluorescence images of a 200-day-old human retinal organoid expressing membrane-targeted GFP in photoreceptors, acquired using EMSIM (left), conventional MSIM (center), and wide-field fluorescence microscopy (right). All images were acquired at 37 °C and 95% relative humidity. **(a–l)** Optical sectioning at an imaging depth of 20 µm. **(m–x)** Optical sectioning at an imaging depth of 40 µm. **(a,e,i,m,q,u)** Representative en face views at the indicated imaging depths. **(b–d,f–h,j–l,n–p,r–t,v–x)** Corresponding magnified and orthogonal views of selected cellular structures. Images in (**a–x**) were acquired at an excitation power of approximately 37.6 nW per focus and a scanning frequency of 100 Hz, corresponding to a spatially averaged radiant exposure of 474 mJ cm^−2^ per reconstructed axial plane. **(y–aa)** Three-dimensional renderings of the retinal organoid over an axial range of 100 µm and a lateral extent of 200 µm, acquired at 127 nW per focus and 100 Hz, corresponding to a radiant exposure of 1,603 mJ cm^−2^ per reconstructed axial plane, with an axial sampling interval of 2 µm. Both MSIM modalities reveal individual cellular structures that are largely obscured by out-of-focus fluorescence in wide-field images. Scale bars: 10 µm in (**a,e,i,m,q,u**) and 5 µm in (**b–d,f–h,j–l,n–p,r–t,v–x**).

To quantify optical sectioning performance in this densely structured, living three-dimensional specimen, we analyzed the axial fluorescence intensity profile of an individual GFP-labelled photoreceptor. A side-by-side comparison of the corresponding axial image stacks acquired with wide-field fluorescence microscopy, EMSIM, and conventional MSIM is provided in Supplementary Video 1. For each imaging modality, the spatially averaged fluorescence intensity within a fixed region of interest encompassing the photoreceptor was evaluated as a function of axial position. The resulting normalized axial intensity profiles exhibited full widths at half maximum (FWHM) of 12.32 µm, 4.72 µm, and 3.70 µm for wide-field fluorescence microscopy, EMSIM, and conventional MSIM, respectively (Supplementary Note 4).

Although the axial intensity profile obtained with EMSIM was approximately 28% broader than that obtained with conventional MSIM, EMSIM reduced the axial profile width by approximately 62% relative to wide-field fluorescence microscopy. Since these measurements were performed on an individual photoreceptor rather than a sub-resolution fluorescent emitter, they characterize effective optical sectioning at the cellular level rather than the intrinsic axial point spread function of the imaging system. This approach was chosen to assess optical sectioning under biologically relevant conditions in a densely structured, scattering tissue, where the rejection of out-of-focus fluorescence is particularly important. These results demonstrate the preservation of substantial computational optical sectioning with asynchronous fluorescence detection.

We further investigated volumetric imaging of a living human retinal organoid over an axial range of approximately 100 *µ*m, using an excitation power of 127 nW per focus, a scanning frequency of 100 Hz, and an axial sampling interval of 2 *µ*m. These parameters correspond to a nominal acquisition time of 4 s and a spatially averaged radiant exposure of approximately 1.60 J cm^−2^ per reconstructed axial plane. As in the optical sectioning experiments, acquisition conditions were selected to ensure sufficient image quality with conventional MSIM, allowing a direct comparison between the three imaging modalities. Four laterally displaced volumes were acquired to visualize a larger region of the organoid.

Both EMSIM and conventional MSIM revealed individual cellular structures throughout the reconstructed volume [Fig. 4(y,z)], whereas the corresponding wide-field reconstruction was dominated by diffuse out-of-focus fluorescence [Fig. 4(aa)].

Beyond the two-dimensional cellular experiments, these results demonstrate the applicability of event-based fluorescence detection to volumetric imaging of densely structured, living biological tissues. The ability of EMSIM to distinguish individual cellular structures within a living human retinal organoid over an axial range of 100 µm, under controlled physiological conditions, highlights its potential for investigating cellular organization and dynamics, as well as for future longitudinal imaging of complex three-dimensional biological systems.

## 3. Discussion

EMSIM demonstrates the potential of asynchronous detection for scanned fluorescence microscopy. Although the reconstructed imaging rates demonstrated here remain below those achievable with high-speed spinning-disk confocal microscopy, EMSIM addresses a distinct acquisition challenge: accelerating multifocal fluorescence imaging while retaining the spatial information required for computational pinholing and pixel reassignment [16, 17].

A particularly interesting aspect of EMSIM is the preservation of relative fluorescence intensities despite the intrinsically nonlinear detection principle of event cameras. In an idealized event-generation model, a positive event is generated when the increase in logarithmic intensity reaches a contrast threshold *C*_+_ [18]. For a fluorescence signal *F* superimposed on a positive background intensity *B*, the number of positive events generated during a monotonic intensity increase can be approximated by

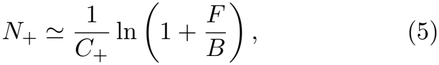

neglecting the discrete nature of event generation, noise, and finite sensor bandwidth. For sufficiently small relative intensity variations (*F/B ≪* 1), this expression reduces to

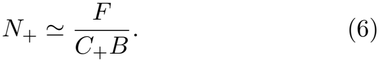

This continuous approximation remains valid provided that the intensity variations are sufficiently large relative to the contrast threshold to generate multiple events. The model illustrates how an approximately proportional fluorescence response can emerge from logarithmic intensity encoding, whereas larger relative intensity variations produce a compressive response. The finite temporal response of the sensor could partly explain the reduced compression observed at higher scanning frequencies. The logarithmic model alone, however, cannot account for this frequency dependence, which also involves threshold-crossing dynamics and noise.

Unlike integrating detectors, event cameras encode temporal intensity variations rather than accumulated photoelectrons. Shortening the illumination duration therefore does not necessarily produce a proportional reduction in the reconstructed signal. Signal retention exceeding the inverse-frequency dependence expected for ideal temporal integration reflects this difference in signal encoding rather than enhanced photon collection efficiency.

From a quantitative imaging perspective, preserving relative fluorescence intensities within an image and recovering a common intensity scale across acquisitions constitute two distinct challenges. The empirical gain correction demonstrated here provides a first step towards addressing the latter. However, accurate prediction of the overall gain does not guarantee equivalent accuracy at the individual pixel level, and the fitted power-law exponent describes a specific set of acquisition conditions rather than a universal scaling law. Independent acquisitions across multiple fields of view, biological specimens, excitation powers, and sensor configurations are required to establish the generalizability and reproducibility of this intensity correction. Absolute fluorescence quantification will require dedicated calibration.

Nanowatt-level excitation powers per focus have previously been employed in multifocal structured illumination microscopy [16]. The principal advantage of EMSIM lies in its ability to reduce the excitation energy required per reconstructed image through faster scanning, without increasing instantaneous excitation power. Beyond excitation power per focus, peak irradiance and spatially averaged radiant exposure per reconstructed image provide more transferable metrics for comparing fluorescence microscopy techniques with different illumination geometries [4, 23].

At 31.9 nW per focus and a scanning frequency of 1.6 kHz, these quantities are estimated to be 2.13 W cm^−2^ and 25.2 mJ cm^−2^, respectively (using the power convention defined in Methods). For comparison, the experimental parameters reported in the original MSIM implementation by York et al. [16] yield an estimated radiant exposure of approximately 58–715 mJ cm^−2^ per reconstructed image at 488 nm, assuming that the reported excitation powers correspond to the active illumination periods. This estimate accounts for the reported illumination diameter of approximately 50 *µ*m and the 224 illumination patterns, each displayed for 2.2 ms.

Despite employing 400 scanning positions per reconstructed image compared with 224 in the original MSIM implementation, EMSIM achieves a fourfold higher reconstructed image acquisition rate while operating at an estimated 2.3- to 28-fold lower radiant exposure per image. Although differences in sample properties, illumination geometry, power calibration, and spatial resolution preclude a direct comparison of imaging performance, these values highlight the potential of event-based detection for low-exposure, high-speed fluorescence imaging.

The relatively low peak irradiance results from the low effective illumination NA employed here, whereas the low radiant exposure results from the combination of low excitation power per focus, a sparse excitation lattice, and rapid scanning. The peak irradiance estimate assumes a Gaussian excitation profile and uses the measured fluorescence spot width as a proxy for the excitation spot width.

Combining low instantaneous irradiance with low radiant exposure per reconstructed image is particularly attractive for longitudinal fluorescence microscopy, where photobleaching and phototoxicity depend on both cumulative excitation energy and illumination conditions [4–6, 24]. For a fixed number of reconstructed images, faster acquisition at constant excitation power reduces the cumulative radiant exposure. Under continuous illumination, however, increasing the imaging rate does not reduce cumulative radiant exposure over a fixed observation period. The biological benefit therefore depends on the acquisition protocol and temporal sampling requirements. Direct measurements of photobleaching, phototoxicity, and cell viability remain necessary to establish these benefits experimentally.

The estimated reduction in data volume by a factor of up to 33.5 relative to frame-based acquisition further increases the potential of EMSIM for longitudinal and volumetric imaging. The reduction increased with scanning frequency across all investigated excitation powers. Unlike conventional frame-based acquisition, event-based data volume depends on the spatial and temporal distribution of detectable intensity variations. The estimated data reduction is therefore sample- and acquisition-dependent rather than a fixed compression factor.

Importantly, volumetric imaging of living human retinal organoids establishes the applicability of EMSIM beyond two-dimensional cellular preparations. In densely structured biological tissues, fluorescence scattering and out-of-focus contributions [17, 25] can generate events outside the expected excitation regions, making computational optical sectioning particularly valuable. The ability to distinguish individual cellular structures within these living three-dimensional tissues demonstrates the compatibility of asynchronous fluorescence detection with complex biological specimens. Extending volumetric EMSIM to the lower radiant exposures and higher scanning frequencies demonstrated in two-dimensional imaging is a natural next step towards longitudinal studies of living tissues.

The maximum scanning frequency investigated here was limited by the galvanometric scanning system rather than by an established fundamental limit of event-based detection. Faster scanning technologies [26, 27], combined with event sensors offering improved quantum efficiency, low-light temporal response, and reduced noise [28], could further extend the operating range of EMSIM. Optimization of sensor contrast thresholds will also be important to balance background rejection against the preservation of weak fluorescence signals.

Dedicated reconstruction strategies represent another opportunity for improvement. Neural-network-based event-to-intensity reconstruction [29] and polarity-based deconvolution, analogous to methods used in differential interference contrast microscopy [30], did not improve image quality relative to direct positive-event accumulation in our experimental configuration. Reconstruction methods explicitly accounting for local background intensity, contrast thresholds, and sensor temporal response could improve fluorescence intensity recovery and provide a more general framework for quantitative event-based microscopy.

More broadly, EMSIM illustrates how adapting the detection architecture to the spatiotemporal structure of fluorescence signals can overcome acquisition constraints inherent to conventional frame-based microscopy. This principle could extend beyond MSIM to other scanned fluorescence imaging techniques, opening new opportunities for high-speed, low-exposure imaging of living biological systems.

## 4. Methods

### 4.1. Optical setup and data acquisition

The EMSIM system was implemented on an inverted commercial microscope (Olympus IX83) using a 488-nm diode laser (Cobolt 06-MLD, HÜBNER Photonics, maximum output power of 200 mW) for fluorescence excitation.

The laser beam was coupled into a 2-m-long single-mode optical fiber (S405-XP, Thorlabs) and subsequently collimated using an achromatic doublet with a focal length of 30 mm.

The collimated beam was directed onto a first single-axis galvanometric mirror (GVS001, Thorlabs), optically conjugated to a second orthogonally oriented galvanometric mirror through a unit-magnification 4*f* relay comprising two 100-mm focal-length achromatic doublets (AC254-100-A, Thorlabs).

A second 4*f* relay, comprising achromatic doublets with focal lengths of 100 and 300 mm (AC254-100-A and AC254-300-A, Thorlabs), relayed the scanned illumination beam to a microlens array with a lateral magnification of three.

The microlens array (MLA150-5C, Thorlabs), with a microlens pitch of 150 *µ*m and a clear microlens aperture diameter of 140 *µ*m, generated approximately 3,600 excitation foci. A subsequent 150-mm focal-length achromatic doublet (AC254-150-A, Thorlabs) coupled the multifocal excitation pattern to the microscope objective. The illumination optics were initially designed to distribute the multifocal excitation pattern over approximately the entire imaging field of the Kinetix camera (347 ×347 *µ*m^2^ in the sample plane with the 30× objective), thereby maximizing the accessible field of view.

Imaging was performed using a 30× /1.05-NA silicone immersion objective (UPLSAPO30XSIR, Olympus/Evident). A 10 ×/0.25-NA air objective (PLN10X, Olympus/Evident) was used exclusively for the fluorescent bead characterization presented in Supplementary Note 3.

Fluorescence emission was spectrally separated from the excitation light using a multiband fluorescence filter (441/511/593/684/817 BrightLine, Semrock) and divided between two detection channels using a nominally 50:50 beamsplitter (BSW10R, Thorlabs).

The conventional MSIM detection channel comprised a scientific complementary metal–oxide–semiconductor (sCMOS) camera (Kinetix, Teledyne Photometrics), with a physical pixel pitch of 6.5 *µ*m. The EMSIM detection channel comprised an event-based camera (EVK4, Prophesee), with a physical pixel pitch of 4.86 *µ*m.

An additional detection relay comprising two achromatic doublets with focal lengths of 100 and 150 mm (AC254-100-A and AC254-150-A, Thorlabs) provided a lateral magnification of 1.5 in the sCMOS detection channel.

With the 30 ×objective, the effective sample-plane pixel pitches were approximately 144.4 nm and 162 nm for the sCMOS and event-based detection channels, respectively. The relative magnification between the two channels was verified experimentally from the spacing between adjacent excitation foci.

The spatial extent of the excitation foci was characterized using a thin fluorescent layer deposited at the bottom of a multiwell plate. The recorded fluorescence spots exhibited full widths at half maximum (FWHM) of approximately 8 pixels on the sCMOS camera and 7.13 pixels on the event-based camera, corresponding to 1.16 and 1.15 *µ*m in the sample plane, respectively.

Assuming approximately Gaussian excitation and detection intensity distributions, the excitation spot FWHM was estimated by subtracting in quadrature the diffraction-limited detection point spread function (PSF) FWHM (approximately 0.25 *µ*m at a representative fluorescence emission wavelength of 520 nm) from the fluorescence spot FWHM measured with the sCMOS camera, yielding approximately 1.13 *µ*m.

The corresponding equivalent diffraction-limited illumination numerical aperture was estimated as

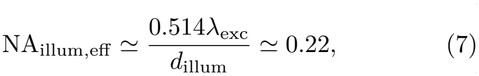

where *λ*_exc_ = 488 nm and *d*_illum_ is the estimated excitation spot FWHM.

The relatively low effective illumination numerical aperture resulted in excitation spots substantially broader than the diffraction-limited detection PSF, reducing the peak excitation irradiance for a given excitation power per focus while retaining the high collection numerical aperture of the microscope objective.

The experimentally measured fluorescence spot FWHM of approximately 1.15 *µ*m was used as a proxy for the excitation spot width in the peak irradiance calculations.

The multifocal excitation pattern was raster scanned over a 20 ×20 grid comprising 400 scanning positions, with a nominal lateral scanning increment of approximately 282 nm with the 30× objective.

The conventional MSIM image presented in Fig. 1 was acquired using the Kinetix camera in its 16-bit Dynamic Range mode using a 2400 ×2400 pixel acquisition format at a scanning frequency of 100 Hz. The reconstructed image was subsequently cropped for visualization.

For all subsequent comparative acquisitions, both detectors used a reduced acquisition format of 1280 ×720 pixels to enable higher sCMOS frame rates and facilitate simultaneous acquisition with the event-based camera. With the 30× objective, these formats corresponded to fields of view of approximately 185× 104 *µ*m^2^ and 207× 116 *µ*m^2^ for the sCMOS and event-based cameras, respectively. The sCMOS camera was operated in its 8-bit Speed mode, providing 256 grey levels and a manufacturer-specified line readout time of 0.625 *µ*s. For the selected image format, this corresponds to a nominal sensor readout time of approximately 450 *µ*s.

In comparison, the 12-bit Sensitivity and 16-bit Dynamic Range modes have nominal line readout times of approximately 3.53 and 3.75 *µ*s, respectively. For the same image format, these readout times correspond to theoretical upper frame-rate limits of approximately 393 and 370 frames s^−1^, respectively, excluding additional acquisition overhead. Neither mode could therefore support the three highest scanning frequencies investigated in this study (700, 1,400, and 1,600 Hz).

The 8-bit Speed mode was consequently maintained throughout the comparative acquisitions to ensure consistent detector settings across all excitation powers and scanning frequencies, at the expense of reduced intensity digitization.

For the structural and quantitative comparisons presented in Figs. 2 and 3, scanning frequencies of 200, 700, 1,400, and 1,600 Hz were investigated, corresponding to nominal reconstructed image rates of 0.5, 1.75, 3.5, and 4 frames s^−1^, respectively.

Both detectors recorded fluorescence simultaneously from the same sample region under identical excitation and scanning conditions. All comparative datasets presented in Figs. 2 and 3 were acquired from the same field of view of fixed human iPSC-derived Müller glial cells (hiMGCs), with F-actin labelled using Alexa Fluor 488 Phalloidin.

The sCMOS exposure times were 4.4 ms, 828 *µ*s, 114 *µ*s, and 25 *µ*s at scanning frequencies of 200, 700, 1,400, and 1,600 Hz, respectively.

These exposure settings corresponded to an approximately constant non-integrating interval of 600 *µ*s per scanning period. The effective integration time under the implemented acquisition protocol can therefore be described as

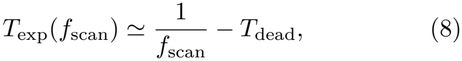

where *T*_dead_ ≃600 *µ*s represents the effective non-integrating interval associated with the synchronized acquisition protocol.

The corresponding integration duty cycle is

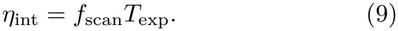

The integration duty cycle consequently decreased from 88% at 200 Hz to approximately 58%, 16%, and 4% at 700, 1,400, and 1,600 Hz, respectively.

The effective non-integrating interval of 600 *µ*s was longer than the nominal sensor readout time of 450 *µ*s and characterizes the implemented synchronized acquisition protocol rather than the intrinsic sensor readout time alone. The theoretical consequences of this effective non-integrating interval for fluorescence signal retention, excitation power, and radiant exposure are detailed in Supplementary Note 1.

The galvanometric scanning sequence and camera synchronization were controlled using a National Instruments CompactDAQ system (cDAQ-9174 chassis equipped with NI 9263 analog output modules).

Scanning waveforms and hardware synchronization signals were generated using custom acquisition software (see Software and data analysis).

Both detectors were synchronized with the scanning sequence using hardware trigger signals generated by the data acquisition system. These signals were recorded as external synchronization events in the EVK4 raw data stream.

For event-based detection, the positive and negative contrast-threshold bias parameters, `bias_diff_on` and `bias_diff_off`, were set to −20 and −40, respectively, for all acquisitions except those on living retinal organoids, for which both parameters were set to −10.

### 4.2. Excitation power and energy characterization

The total excitation power, *P*_pupil_, was measured at the objective pupil using a photodiode power sensor (S120C, Thorlabs; 400–1,100 nm, 50 mW) and cross-checked using independent power meters. Correction for objective transmission was applied.

The reported mean excitation power per focus was calculated as

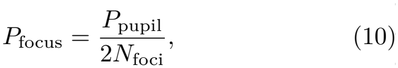

where *N*_foci_ ≈3, 600 denotes the number of simultaneously illuminated excitation foci. The factor of two accounts for the nominal 50:50 fluorescence splitting between the detection channels. The reported excitation powers, energies, irradiances, and radiant exposures thus represent single-camera-equivalent estimates, rather than direct measurements of the specimen exposure during the dual-camera acquisitions. This convention assumes a linear fluorescence response and equal collection in the two channels.

The three excitation conditions investigated in Figs. 2 and 3 corresponded to estimated mean excitation powers of 256 nW, 31.9 nW, and 8.94 nW per focus.

Assuming continuous illumination throughout each scanning period, the nominal excitation energy per focus per scanning position is

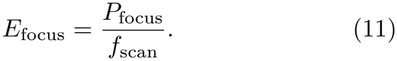

The corresponding total excitation energy per reconstructed image is

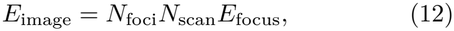

where *N*_scan_ denotes the number of scanning positions per reconstructed image.

For identical excitation powers and scanning sequences, the excitation energy per image therefore scales inversely with the scanning frequency.

The illumination duration is distinct from the effective integration time of the frame-based detector, which may be reduced by readout and synchronization constraints (Supplementary Note 1). Illumination remained active during transitions between scanning positions.

Assuming a circular Gaussian excitation profile, the peak excitation irradiance was estimated as

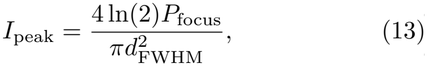

where *d*_FWHM_ denotes the excitation spot FWHM.

The spatially averaged radiant exposure per reconstructed image was calculated using the same power convention as

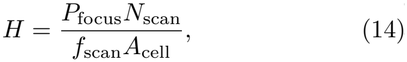

where *N*_scan_ = 400 is the number of scanning positions per reconstructed image, *f*_scan_ is the scanning frequency, and 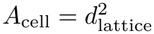 is the area of an elementary unit cell of the square excitation lattice, with an experimentally measured inter-focus spacing of *d*_lattice_ ≃5.63 *µ*m. This expression assumes continuous illumination throughout the scanning sequence and approximately uniform spatial coverage of the excitation lattice.

Using the measured fluorescence spot width of approximately 1.15 *µ*m as a proxy for the excitation spot width, an excitation power of 31.9 nW per focus at 1,600 Hz corresponds to a nominal excitation energy of 20.0 pJ per focus per scanning position, an estimated Gaussian-equivalent peak irradiance of 2.13 W cm^−2^, and a spatially averaged radiant exposure of 25.2 mJ cm^−2^ per reconstructed image.

### 4.3. Image reconstruction

Conventional MSIM and EMSIM images were reconstructed using equivalent computational pipelines based on digital pinholing and summation. Additional pixel reassignment and Richardson–Lucy deconvolution were assessed using fluorescent beads (Supplementary Note 3).

For conventional MSIM, the fluorescence intensity distribution recorded at each scanning position was used directly. For EMSIM, positive events were accumulated into two-dimensional event-count maps over successive scanning periods of duration 1*/f*_scan_, using the recorded synchronization events to align the acquisition with the scanning sequence.

Excitation-focus positions were calibrated using a homogeneous fluorescent sample prepared by applying green highlighter to a glass-plate (170 *µ*m thickness), and spot-detection tools in Fiji.

Digital pinholing was performed using circular binary apertures centered on the calibrated excitation-focus positions. For both detectors, a pinhole diameter of 8 pixels was used with both objectives. With the 30× objective, this corresponds to approximately 1.16 *µ*m for the sCMOS camera and 1.30 *µ*m for the event camera in the sample plane.

For pixel-reassigned reconstructions, spatially filtered fluorescence distributions were reassigned towards their corresponding excitation-focus centers [31], using a spatial contraction factor of *α* = 0.7, i.e., each pixel was reassigned to 70% of its original distance from the focus, corresponding to a contraction by a factor of approximately 1.43.

The contributions from individual scanning positions were summed and divided by a flat-field image reconstructed from the homogeneous fluorescent sample using the same acquisition and reconstruction protocol.

Richardson–Lucy deconvolution was performed using Deconwolf (precompiled Windows executable), with a theoretical PSF sampled at the corresponding detector’s effective sample-plane pixel pitch and 10 iterations for both detection modalities [32].

All reconstructed MSIM and EMSIM images presented in the main manuscript were obtained by digital pinholing and summation, without pixel reassignment or Richardson–Lucy deconvolution. Pixel reassignment and deconvolution were applied exclusively to the fluorescent bead experiment presented in Supplementary Note 3.

The reconstruction pipeline was additionally assessed using fluorescent beads with a nominal diameter of 1 *µ*m (Supplementary Note 3).

### 4.4. Image registration and structural fidelity

Structural fidelity was assessed using a common conventional MSIM reference image acquired at 256 nW per focus and 200 Hz.

Spatial registration between the two detection modalities was performed using their respective images acquired under these conditions.

Speeded-Up Robust Features (SURF) [33] were used for feature detection and matching, followed by robust affine transformation estimation using random sample consensus (RANSAC) [34].

The selected orientation correction and affine transformation were applied identically to all EMSIM images.

A fixed binary cellular mask was manually defined from the reference image to prevent background noise in regions devoid of cellular structures from dominating the analysis. The analysis domain, Ω, was defined as the intersection of this mask and the common set of pixels containing finite intensities across all registered images.

Structural fidelity was quantified using the Pearson correlation coefficient (PCC),

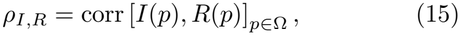

where *I* and *R* denote the evaluated and reference images, respectively.

The PCC characterizes spatial intensity correspondence independently of global additive offsets and positive multiplicative intensity scaling [22].

Conventional background-based signal-to-noise ratio metrics were not retained because threshold-based event detection resulted in near-zero background variance and artificially inflated estimates that did not necessarily reflect the preservation of cellular fluorescence information.

No additional spatial filtering or display contrast adjustments were applied before correlation analysis.

Because the reference image was acquired using conventional MSIM, this comparison may favour images acquired using the same detection modality. The reference image’s self-correlation is unity by definition and does not constitute an independent measurement of structural fidelity.

### 4.5. Quantitative fluorescence intensity analysis

Quantitative imaging performance was assessed through the proportionality of the median fluorescence intensity response, pixel-wise intensity correspondence, relative signal retention, and frequency-dependent gain correction. Following spatial registration, identical regions of interest were extracted from all images. Background subtraction was performed independently for each image using the mean intensity within a fixed cell-free region. The same cellular mask was applied across all acquisition conditions.

For this analysis, the conventional MSIM image acquired at 31.9 nW per focus and 200 Hz was selected as the common fluorescence intensity reference. Non-finite pixel values and negative background-subtracted reference intensities were excluded.

#### Fluorescence intensity response

Pixels were grouped into 40 equally spaced intensity intervals according to their intensity in the common reference image. Only intervals containing at least four valid pixels were retained.

For each interval Ω_*k*_, the median reference intensity and corresponding median reconstructed signal were calculated as

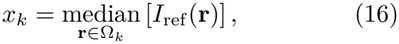

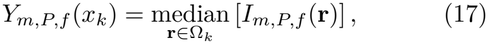

where *m, P*, and *f* denote the detection modality, excitation power, and scanning frequency, respectively.

The median intensity-response curves were normalized independently for each detection modality and excitation power to their corresponding response at the reference scanning frequency *f*_0_ = 200 Hz.

For Fig. 3, the normalization intensity was defined as

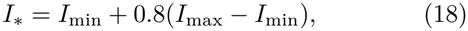

where *I*_min_ and *I*_max_ are the minimum and maximum retained median reference intensities. The factor of 0.8 was chosen to evaluate signal retention toward the upper end of the reference intensity range while avoiding its extreme endpoint. The robustness of the observed retention trends to alternative evaluation metrics is demonstrated in Supplementary Note 2.

The normalized median response was calculated as

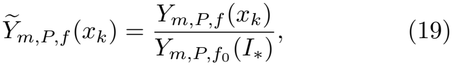

where the denominator was obtained by linear interpolation.

The same normalization factor was applied across all scanning frequencies for a given excitation power and detection modality.

To assess the robustness of the signal-retention analysis, complementary estimators based on the fitted response amplitude, integrated median response, and fitted response slope were evaluated (Supplementary Note 2). Amplitude-based estimators yielded consistent trends, while the slope-based estimator provided complementary information on response gain.

#### Intensity-response proportionality

Following background subtraction, proportionality between the reconstructed fluorescence signal and the reference intensity was assessed using a linear model constrained to pass through the origin,

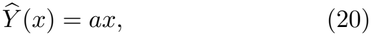

where *a* denotes the fitted response slope.

The model was fitted to the normalized median intensity-response curves using ordinary least squares, assigning equal weight to each retained intensity interval.

Response proportionality was quantified using the centered coefficient of determination,

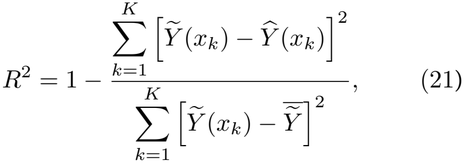

where *K* denotes the number of retained intensity intervals.

Because the fitted model was constrained to pass through the origin, negative *R*^2^ values were possible when the proportional model provided a poorer description of the data than a constant model based on the mean response.

This metric characterizes the proportionality of the median fluorescence response rather than absolute radiometric accuracy or individual pixel-level fidelity.

Complementary characterization using affine linear, logarithmic, and saturating exponential models is provided in Supplementary Note 2.

#### Pixel-wise intensity correspondence

To complement the analysis of median intensity responses, pixel-wise intensity correspondence was quantified using the PCC between the background-subtracted reconstructed images and the common fluorescence intensity reference acquired using conventional MSIM at 31.9 nW per focus and 200 Hz.

Correlation was calculated directly over the valid pixels within the fixed cellular mask, without intensity binning.

The combined analysis of median-response proportionality and pixel-wise correspondence distinguishes approximately proportional ensemble responses from the preservation of local fluorescence intensity variations.

The self-correlation and proportional fit of the reference image are unity by definition.

#### Relative signal retention

Relative signal retention, expressed as a percentage, was calculated independently for each detection modality and excitation power as

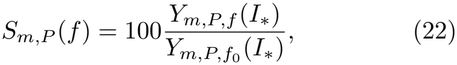

using linear interpolation at the fixed reference intensity *I*_∗_.

By definition, *S*_*m,P*_ (*f*_0_) = 100%.

For ideal temporal integration at constant excitation power, assuming an integration time equal to the full scanning period, the expected relative signal retention is

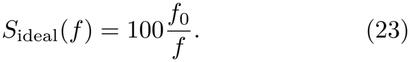

For the implemented sCMOS acquisition protocol, the expected signal retention under a linear integration model is instead given by

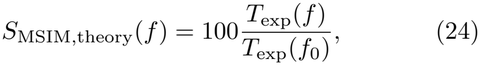

assuming a constant mean detected fluorescence flux during integration.

These theoretical benchmarks provide a comparative framework for interpreting signal retention as a function of scanning frequency, but do not constitute a physical model of event-based detection or a comparison of absolute detector sensitivity.

The influence of the non-integrating interval on conventional MSIM signal retention is further discussed in Supplementary Note 1.

For the complementary signal-retention analysis presented in Supplementary Note 2, the fixed reference intensity was set to 100 arbitrary units, corresponding to approximately 75% of the retained reference intensity range. All supplementary retention metrics were expressed relative to their corresponding values at 200 Hz, independently for each detection modality and excitation power.

#### Frequency-dependent gain correction

To investigate whether EMSIM acquisitions performed at different scanning frequencies could be placed on a common relative intensity scale, an empirical frequency-dependent gain model was evaluated at an excitation power of 31.9 nW per focus.

The gain was estimated from the slope of the proportional relationship between the reconstructed fluorescence response and the common reference intensity.

Its frequency dependence was described using a power-law model,

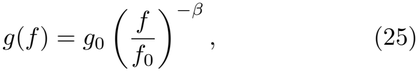

where *g*_0_ denotes the fitted gain at the reference frequency *f*_0_ = 200 Hz, and *β* is an empirical scaling exponent.

The reconstructed intensity was corrected for the predicted frequency-dependent gain according to

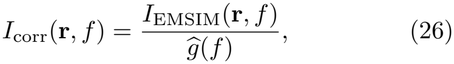

where *ĝ*(*f*) denotes the gain predicted by the fitted model.

Predictive performance was assessed using leave-one-frequency-out cross-validation. For each iteration, the gain model was fitted using three scanning frequencies and evaluated at the excluded fourth frequency.

The predicted gain was compared with the gain independently estimated from the held-out acquisition. The relative gain prediction error was calculated as

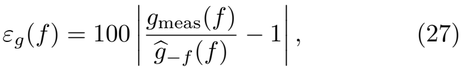

where *ĝ_−f_* (*f* ) denotes the gain predicted without including frequency *f* in the model fit, and *g*_meas_(*f* ) denotes the gain estimated from the corresponding acquisition.

Median intensity responses and individual pixel intensities were additionally analysed to distinguish global gain prediction from local intensity reconstruction accuracy.

The gain model was evaluated using acquisitions from the same field of view, at a fixed excitation power and constant event-camera bias settings. It therefore represents an empirical relative intensity correction rather than an absolute radiometric calibration or a universally applicable model of event-based fluorescence detection.

### 4.6. Three-dimensional imaging of retinal organoids

Optical sectioning and volumetric imaging were investigated using living 200-day-old human retinal organoids expressing membrane-targeted GFP in cone photoreceptors.

For retinal organoid imaging, the event-camera bias parameters `bias_diff_on` and `bias_diff_off` were both set to −10.

Imaging was performed using the 30× /1.05-NA silicone immersion objective, with an effective illumination NA of approximately 0.22.

The origin of the axial coordinate (*z* = 0) was set at the first detectable fluorescent structure when scanning from the glass bottom towards the organoid interior, close to the glass substrate. Imaging depths were measured relative to this position.

For the optical sectioning experiments [Fig. 4(a–x)], 400 axial planes were acquired at an axial sampling interval of 0.1 µm, covering a nominal axial range of 40 µm.

Each plane was acquired using 400 scanning positions at a scanning frequency of 100 Hz and an estimated mean excitation power of 37.6 nW per focus.

Effective optical sectioning was further quantified by analysing the axial fluorescence intensity profile of an individual GFP-labelled photoreceptor within a retinal organoid.

For each imaging modality, the mean fluorescence intensity within a fixed 50× 50-pixel region of interest encompassing the photoreceptor was calculated at each axial position (see Supplementary Video 1 for the corresponding axial image sequences).

The resulting axial intensity profiles were independently min–max normalized and aligned to their respective intensity maxima. The full width at half maximum (FWHM) was determined by linear interpolation between adjacent axial sampling positions surrounding the half-maximum intensity crossings (Supplementary Note 4).

Because the analysed photoreceptor represents a finite biological structure rather than a sub-resolution fluorescent emitter, the measured axial profile widths characterize effective optical sectioning at the cellular level rather than the intrinsic axial PSF of the imaging system.

For volumetric imaging [Fig. 4(y–aa)], 50 axial planes were acquired at an axial sampling interval of 2 µm, covering a nominal axial range of 100 µm.

Four laterally displaced volumes were acquired using translation steps of 200 µm and 90 µm along the *x* and *y* directions, respectively.

Each plane was acquired using 20× 20 scanning positions at a scanning frequency of 100 Hz and an estimated mean excitation power of 127 nW per focus.

The nominal acquisition times were therefore 4 s per plane and 200 s per 50-plane volume, excluding additional acquisition and sample translation overheads.

The excitation powers and scanning frequencies were selected to provide sufficient signal quality for conventional frame-based MSIM, thereby enabling comparison between the two detection modalities under identical excitation conditions.

These experiments were not designed to establish the minimum excitation power or maximum scanning frequency achievable with EMSIM in scattering biological specimens.

Wide-field reference images were acquired by scanning the excitation pattern while integrating fluorescence over the complete scanning sequence.

Representative en face and orthogonal sections, magnified cellular structures, and three-dimensional renderings were used to compare EMSIM, conventional MSIM, and wide-field fluorescence microscopy.

Volume registration and three-dimensional visualization were performed using StackReg and the three-dimensional rendering tools available in Fiji, respectively.

### 4.7. Raw data volume

Data volumes were compared between conventional MSIM and EMSIM across the 12 acquisition conditions investigated in Figs. 2 and 3, corresponding to three excitation powers per focus (256, 31.9, and 8.94 nW) and four scanning frequencies (200, 700, 1,400, and 1,600 Hz).

For conventional MSIM, a complete scanning sequence comprises 400 intensity frames of 1280 ×720 pixels recorded in the 8-bit Speed mode. The pixel data volume was calculated as 400× 1280 ×720 bytes, corresponding to 368.64 MB (approximately 369 MB, with 1 MB = 10^6^ bytes), excluding file-format overhead.

For EMSIM, data volumes were measured directly from the native event acquisition files prior to reconstruction or additional compression. These files contain asynchronously recorded events, including their spatial coordinates, timestamps, and polarities, together with external synchronization events.

The estimated data volume reduction factor was calculated as the ratio of the theoretical MSIM volume to the recorded EMSIM file size for each acquisition condition, assuming that each event file corresponds to one complete 400-position scanning sequence. The complete comparison is reported in Supplementary Note 2 (Supplementary Table S4).

Event-based data volume depends on the fluorescence distribution, scanning frequency, sensor bias settings, and event encoding format, whereas frame-based data volume depends on the detector format, bit depth, and number of recorded frames.

### 4.8. Sample preparation

Fixed hiRPE and hiMGC samples were imaged at ambient temperature, without temperature or humidity control.

#### 4.8.1. Human iPSC-derived retinal pigment epithelial cells

Retinal pigment epithelial (RPE) cells were obtained by differentiation of the established human induced pluripotent stem cell (hiPSC) clone hiPSC-2, following previously described protocols [35, 36].

Cryopreserved hiPSC-derived RPE cells (hiRPE) at passage 2 were thawed and resuspended in ProN2 medium composed of DMEM/F12, 1% MEM non-essential amino acids, 1% N2 supplement, 10 units/mL penicillin, and 10 *µ*g/mL streptomycin (Thermo Fisher Scientific).

Cells were counted using an automated cell counter (Scepter 3.0) and seeded onto Geltrex-coated (Thermo Fisher Scientific) round glass coverslips placed in 24-well plates (Corning), at a density of 5 ×10^4^ cells/cm^2^ in 1 mL of culture medium per well.

After 3 days in culture, cells were fixed in 4% paraformaldehyde (Sigma-Aldrich, 441244) for 10 min and rinsed with Dulbecco’s phosphate-buffered saline (DPBS ; Gibco, 14040141). F-actin was subsequently labelled using Alexa Fluor 488 Phalloidin (Invitrogen, Thermo Fisher Scientific, A12379) at a 1:500 dilution.

Coverslips were mounted onto glass slides using Fluoromount-G mounting medium (Invitrogen, 15586276). Samples were stored at 4 ^*°*^C prior to imaging.

Fixed hiRPE cells were used to illustrate the principle of event-based multifocal fluorescence imaging and to provide a representative comparison between conventional MSIM and EMSIM [Fig. 1(d)].

#### 4.8.2. Human iPSC-derived Müller glial cells

Müller glial cells (MGCs) were obtained by differentiation of the established human induced pluripotent stem cell (hiPSC) clone IDVi005-A (5F), following the protocol previously described by Couturier et al. [37].

Cryopreserved hiPSC-derived Müller glial cells (hiMGCs) at passage 2 were thawed and resuspended in high-glucose Dulbecco’s modified Eagle’s medium (DMEM) supplemented with 10% fetal bovine serum (Gibco, 10270-098) and 1% penicillin–streptomycin (Gibco, 15140-122).

Cells were counted using an automated cell counter (Scepter 3.0) and seeded in Geltrex-coated (Thermo Fisher Scientific) glass-bottom 24-well plates (IBL, Austria, 220.220.042), at a density of 5,000 cells/cm^2^ in 1 mL of culture medium per well.

After 2 days in culture, cells were fixed in 4% paraformaldehyde (Sigma-Aldrich, 441244) for 10 min at 4 °C and rinsed with Dulbecco’s phosphate-buffered saline (DPBS; Gibco, 14040141). F-actin was subsequently labelled using Alexa Fluor 488 Phalloidin (Invitrogen, Thermo Fisher Scientific, A12379) at a 1:500 dilution.

Fixed hiMGCs were used to quantitatively assess structural fidelity, fluorescence intensity response, and signal retention in conventional MSIM and EMSIM across a range of excitation powers and scanning frequencies (Figs. 2 and 3). The use of fixed cells minimized biological variability associated with cellular motion and morphological changes between successive acquisitions, enabling systematic comparison of the two detection modalities under different imaging conditions.

#### 4.8.3. Retinal organoid differentiation

Human retinal organoids were generated from the established hiPSC line 5F following previously established protocols with minor modifications [35, 38].

Retinal differentiation was initiated by switching from mTeSR Plus to TeSR-E6 medium (STEMCELL Technologies), supplemented with N2 from day 2.

On day 28, spontaneously forming neural-like structures were mechanically isolated and maintained as floating organoids in ProB27 medium supplemented with 10 ng/mL FGF2.

On day 35, FGF2 was withdrawn and 10% FBS and 1 mM GlutaMAX were added. On day 84, SM1 was replaced with 2% B27 without vitamin A to favour cone photoreceptor maturation.

Organoids were maintained at 37 °C under 5% CO_2_, with half of the medium renewed every 2–3 days following isolation.

#### 4.8.4. Fluorescent labelling of retinal organoids

Recombinant adeno-associated viral (AAV) vectors were produced and purified as previously described [39], and vector genome titres were determined by droplet digital PCR targeting inverted terminal repeat sequences [40, 41].

Cone photoreceptors were labelled using an AAV2.7m8 vector [42] encoding a Jaws-GFP fusion protein under the cone-specific PR1.7 promoter and incorporating an ER2 endoplasmic reticulum export sequence, resulting in predominantly membrane-associated GFP fluorescence.

On day 185, morphologically mature organoids were individually transduced with 1 ×10^10^ vector genomes in 50 *µ*L of FGF2-free culture medium in 96-well plates.

After 24 h, 100 *µ*L of FGF2-free medium was added. After a further 24 h, organoids were transferred to 24-well ultra-low-attachment plates containing 500 *µ*L of fresh medium per organoid.

Half of the medium was renewed every 2–3 days until imaging.

#### 4.8.5. Live retinal organoid preparation

Organoids were imaged on day 200 of differentiation, 15 days after AAV transduction, following verification of GFP expression by conventional epifluorescence microscopy.

Individual organoids were transferred to a 12-well glass-bottom plate (P12-1.5H-N, Cellvis) containing 500 *µ*L of fresh CO_2_-independent culture medium per well.

Organoids were allowed to settle onto the cover glass and imaged live, without fixation, embedding, or mounting medium, in a stage-top incubator (Okolab, Italy) maintained at 37 °C and 95% relative humidity, under ambient atmospheric CO_2_ conditions without CO_2_ regulation.

Following imaging, organoids were returned to the incubator. Imaging was performed on multiple organoids within and across independent differentiation batches.

### 4.9. Ethical statement

Post-mortem human eye tissue used to derive the parental hiPSC line 5F (IDVi005-A) employed in this study was collected within 24 h of death from bodies donated to science at the Laboratory of Anatomy, Faculty of Medicine of Saint-Étienne, France, in accordance with French bioethics law.

Donor confidentiality was protected in accordance with the tenets of the Declaration of Helsinki, as previously described [38].

The previously established hiPSC-2 line used for RPE differentiation was obtained and used in accordance with the applicable ethical requirements, as described in the referenced protocols [35, 36].

### 4.10. Software and data analysis

Custom acquisition software was developed in MATLAB R2021b (MathWorks) and Python 3.9.0. Camera control and data acquisition relied on PyVCAM (v2.3.2) for the sCMOS camera, the Metavision SDK (v4.6.2, Prophesee) for the event camera, and NI-DAQmx (Python API, v1.4.1) for scanning control and hardware synchronization. The graphical user interface was developed using PySide6 (v6.5.2).

Numerical computation and image processing in Python relied primarily on NumPy (v1.23.4), SciPy (v1.13.1), OpenCV (v4.5.0), and scikit-image (v0.24.0), with computational acceleration provided by CuPy (v11.6.0) and Numba (v0.56.3).

Image reconstruction, spatial registration, quantitative fluorescence intensity analysis, and empirical model fitting were performed using custom MATLAB routines.

Fiji was used for excitation-focus calibration, image visualization, volume registration, and volumetric image processing. Richardson–Lucy deconvolution was performed using Deconwolf.

## Supplementary Information

The Supplementary Information accompanying this article includes:

- **Supplementary Note 1:** Theoretical analysis of the influence of detector readout time on signal integration, excitation power requirements, and radiant exposure in frame-based fluorescence microscopy.
- **Supplementary Note 2:** Extended characterization of fluorescence intensity encoding, response proportionality, relative signal retention, frequency-dependent intensity correction, and raw data volume across acquisition conditions.
- **Supplementary Note 3:** Description of the image reconstruction pipeline and demonstration of computational image sharpening using fluorescent beads.
- **Supplementary Note 4:** Experimental characterization of optical sectioning in living human retinal organoids using widefield fluorescence microscopy, MSIM, and EMSIM.
- **Supplementary Video 1:** Comparative axial image sequences of fluorescently labelled photoreceptors in a living human retinal organoid acquired using widefield fluorescence microscopy, MSIM, and EMSIM.

## Acknowledgements

The authors thank Marina Cunquero for valuable advice on biological sample preparation, and Anis Aggoun for his technical expertise and support with software development and computing.

The authors also thank Serge Picaud for providing access to the neuromorphic camera, Elena Gofas for her contribution to securing part of the funding that made this work possible, and Salvatore Azzollini for his assistance with the order and purchase of the Kinetix camera.

This work was supported by the French National Research Agency (ANR) through the No-D-EYE project (ANR-25-CE19-0433, https://doi.org/10.67599/ANR-25-CE19-0433), by IHU FOReSIGHT (ANR-18-IAHU-0001), and by the European Research Council (ERC) through the OPTORETINA (grant agreement No. 101001841) and LiveOrg (grant agreement No. 101138640) projects. C.C. and I.I. acknowledge financial support from the French National Research Agency (ANR) under grant agreement ANR-24-CE42-4982.

## Author Contributions

TM and KG conceived the overall research project, which was supervised by TM. TM and KG secured funding for the project. The original concept of combining event-based detection with microlens array-based multifocal illumination emerged from discussions between OT and TM. TM designed and built the optical setup with assistance from AK. AK performed most of the data acquisition and developed the acquisition and reconstruction software under the supervision of TM. TM and AK analyzed the data. EA generated retinal organoids with fluorescently labelled photoreceptors under the supervision of DD. RMG prepared and fluorescently labelled hiMGCs under the supervision of SR. CH prepared hiRPE cultures, which were fluorescently labelled by SR. TM, KG, and AK interpreted the results and wrote the manuscript. CC and II contributed to scientific discussions, provided expertise on event-based detection, and contributed to the critical revision of the manuscript. All authors reviewed the manuscript and approved its final version.

## Data Availability Statement

The data that support the findings of this study are available from the corresponding author upon reasonable request.

## Code Availability

The MATLAB code used for spatial registration, structural fidelity assessment, quantitative fluorescence intensity analysis, and signal retention calculations presented in Figs. 2 and 3 and Supplementary Note 2 is available on Zenodo at https://doi.org/10.5281/zenodo.25326834.

## Data availability

The experimental datasets supporting the findings of this study will be made publicly available upon publication of the peer-reviewed article.

