## Supplementary Note 1 for "Event-based multifocal structured illumination microscopy for accelerated low-power fluorescence imaging"

### Supplementary Note 1: Effect of frame-based readout on fluorescence signal retention and excitation energy requirements

#### Effective exposure time and acquisition duty cycle

In conventional multifocal structured illumination microscopy (MSIM), a complete fluorescence intensity frame is acquired at each scanning position. The maximum acquisition rate is therefore constrained by the sensor architecture, the number of pixels to be digitized, the bit depth, and the available readout bandwidth.

Although modern scientific CMOS (sCMOS) cameras can overlap exposure and readout, synchronization between the camera and the multifocal illumination pattern can introduce a non-integrating period during each acquisition cycle.

Assuming a constant effective non-integrating time for a given camera configuration, the scanning period can be expressed as

$$\frac{1}{f_{\text{scan}}} = T_{\text{exp}} + T_{\text{dead}}, \tag{S1}$$

where $f_{\text{scan}}$ is the scanning frequency, $T_{\text{exp}}$ is the effective exposure time, and $T_{\text{dead}}$ is the effective non-integrating time associated with sensor readout and acquisition synchronization. Here, $T_{\text{dead}}$ does not necessarily correspond to the total sensor readout time, since part of the readout process may overlap with exposure.

The effective exposure time is therefore given by

$$T_{\text{exp}} = \frac{1}{f_{\text{scan}}} - T_{\text{dead}}. \tag{S2}$$

The corresponding acquisition duty cycle, $\eta$, is defined as the fraction of the scanning period during which fluorescence photons are integrated by the detector:

$$\eta(f_{\text{scan}}) = f_{\text{scan}} T_{\text{exp}} = 1 - f_{\text{scan}} T_{\text{dead}}. \tag{S3}$$

This model is valid for acquisition conditions satisfying $f_{\text{scan}} T_{\text{dead}} < 1$.

#### Number of detected photoelectrons

Assuming a linear fluorescence response, the photoelectron generation rate, $R_{\text{e}}$, is proportional to the excitation power per focus, $P_{\text{focus}}$:

$$R_{\text{e}} = \kappa P_{\text{focus}}, \tag{S4}$$

where $\kappa$ accounts for the fluorescence properties of the sample, the optical collection efficiency, and the detector quantum efficiency.

The mean number of detected photoelectrons per focus per scanning position is consequently given by

$$N_{\mathrm{e}} = R_{\mathrm{e}} T_{\mathrm{exp}}. \tag{S5}$$

Substituting Eqs. (S2) and (S4) yields

$$N_{\mathrm{e}} = \frac{\kappa P_{\mathrm{focus}}}{f_{\mathrm{scan}}} \left(1 - f_{\mathrm{scan}} T_{\mathrm{dead}}\right). \tag{S6}$$

For an ideal integrating detector with no non-integrating period ($T_{\mathrm{dead}} = 0$), the number of detected fluorescence photons is inversely proportional to the scanning frequency:

$$N_{\mathrm{e,ideal}} = \frac{\kappa P_{\mathrm{focus}}}{f_{\mathrm{scan}}}. \tag{S7}$$

In contrast, for a detector with a non-zero effective readout time, increasing the scanning frequency reduces both the nominal integration period and the acquisition duty cycle. The number of detected photoelectrons therefore decreases more rapidly than predicted by ideal temporal integration.

### Relative fluorescence signal retention

To compare fluorescence signal retention across scanning frequencies, we define the theoretical relative signal retention, $S(f)$, as 100 times the ratio between the mean number of detected photoelectrons at a scanning frequency $f$ and that obtained at a reference scanning frequency $f_0$, under identical excitation power:

$$S(f) = 100 \frac{N_{\mathrm{e}}(f)}{N_{\mathrm{e}}(f_0)}, \tag{S8}$$

where $f = f_{\mathrm{scan}}$.

For an ideal integrating detector, this yields

$$S_{\mathrm{ideal}}(f) = 100 \frac{f_0}{f}. \tag{S9}$$

Accounting for the effective non-integrating time, the relative signal retention predicted by the frame-based detection model becomes

$$S_{\mathrm{frame}}(f) = 100 \frac{f_0}{f} \frac{1 - f T_{\mathrm{dead}}}{1 - f_0 T_{\mathrm{dead}}}. \tag{S10}$$

Apart from the percentage conversion factor of 100, the first factor describes the signal reduction associated with the shorter scanning period, whereas the second factor accounts for the additional signal loss associated with the decreasing acquisition duty cycle.

For $f > f_0$ and $T_{\mathrm{dead}} > 0$, the relative signal retention is lower than that predicted by ideal temporal integration. This difference becomes increasingly pronounced at high scanning frequencies.

### Normalized fluorescence signal retention

For complementary comparison with ideal temporal integration, we additionally define normalized signal retention:

$$S_{\mathrm{norm}}(f) = \frac{f}{f_0} S(f).$$

For the frame-based model, this gives

$$S_{\text{norm,frame}}(f) = 100\frac{1 - fT_{\text{dead}}}{1 - f_0T_{\text{dead}}}.$$

Ideal temporal integration corresponds to a constant normalized signal retention of 100%. For a constant non-zero effective non-integrating time, normalized retention decreases linearly with scanning frequency. Values below 100% indicate additional signal loss relative to ideal temporal integration.

### Excitation power requirements

Maintaining a constant number of detected photoelectrons per scanning position while increasing the scanning frequency requires increasing the excitation power.

For an ideal integrating detector, the required excitation power increases linearly with scanning frequency:

$$\frac{P_{\text{focus,ideal}}(f)}{P_{\text{focus,ideal}}(f_0)} = \frac{f}{f_0}. \tag{S11}$$

For a frame-based detector with a non-zero effective readout time, maintaining the same number of detected photoelectrons requires

$$\frac{P_{\text{focus}}(f)}{P_{\text{focus}}(f_0)} = \frac{f}{f_0}\frac{1 - f_0T_{\text{dead}}}{1 - fT_{\text{dead}}}. \tag{S12}$$

Thus, compensating for the reduction in effective exposure time requires a greater increase in excitation power than would be necessary for an ideal integrating detector. This additional excitation power requirement becomes particularly pronounced as the scanning frequency approaches $1/T_{\text{dead}}$, the limiting frequency of this simplified model.

### Radiant exposure requirements

For continuous illumination and a uniformly scanned excitation lattice, the spatially averaged radiant exposure per reconstructed image is

$$H(f) = \frac{P_{\text{focus}}(f)N_{\text{scan}}}{fA_{\text{cell}}}, \tag{S13}$$

where $N_{\text{scan}}$ is the number of scanning positions per reconstructed image and $A_{\text{cell}}$ is the area of one excitation lattice unit cell. At constant excitation power, $H$ decreases inversely with scanning frequency.

For an ideal integrating detector, maintaining a constant number of detected photoelectrons requires an increase in excitation power proportional to the scanning frequency, leaving the radiant exposure per reconstructed image unchanged:

$$\frac{H_{\text{ideal}}(f)}{H_{\text{ideal}}(f_0)} = 1. \tag{S14}$$

For a non-zero effective non-integrating time, combining Eqs. (S12) and (S13) yields

$$\frac{H_{\text{frame}}(f)}{H_{\text{frame}}(f_0)} = \frac{1 - f_0T_{\text{dead}}}{1 - fT_{\text{dead}}}. \tag{S15}$$

Thus, maintaining a constant number of detected photoelectrons requires both higher excitation power and greater radiant exposure per reconstructed image. This additional energetic penalty arises when illumination continues during the non-integrating interval. If illumination is restricted to the effective exposure interval, the additional radiant exposure penalty disappears in this model, although the instantaneous power requirement remains.

### Application to the experimental acquisition conditions

For the comparative acquisitions presented in Figs. 2 and 3 of the main manuscript, the implemented exposure times and scanning periods correspond to an approximately constant non-integrating interval of 600 $\mu$s. This effective interval exceeds the nominal sensor readout time of 450 $\mu$s for the selected acquisition format in 8-bit Speed mode. Table S1 summarizes the theoretical predictions for this acquisition configuration.

Supplementary Table S1: Theoretical acquisition parameters and compensation factors for an effective non-integrating interval of 600 $\mu$s, relative to 200 Hz. Radiant exposure assumes continuous illumination.

| Scanning frequency (Hz) | 200 | 700 | 1,400 | 1,600 |
| --- | ---: | ---: | ---: | ---: |
| Scanning period ($\mu$s) | 5,000 | 1,429 | 714 | 625 |
| Effective exposure ($\mu$s) | 4,400 | 829 | 114 | 25 |
| Duty cycle (%) | 88 | 58 | 16 | 4 |
| Relative signal retention (%) | 100 | 18.8 | 2.60 | 0.568 |
| Normalized retention (%) | 100 | 65.9 | 18.2 | 4.55 |
| Required power ratio | 1 | 5.31 | 38.5 | 176 |
| Required radiant exposure ratio | 1 | 1.52 | 5.50 | 22 |

Increasing the scanning frequency from 200 to 1,600 Hz would therefore require a 176-fold increase in excitation power and a 22-fold increase in radiant exposure to maintain constant detected photoelectron counts. An ideal integrating detector would require an eightfold increase in power without increasing radiant exposure. Supplementary Fig. S1 illustrates these predictions for several effective non-integrating intervals. The model assumes a linear fluorescence response and does not account for saturation, bleaching, or other frequency-dependent changes in signal generation or reconstruction. These predictions are not fits to experimental data and do not establish that acquisition overhead alone explains the observed MSIM signal loss.

### Implications for event-based detection

Unlike conventional frame-based cameras, event cameras asynchronously report local fluorescence intensity changes without requiring the sequential acquisition of complete intensity frames. Event-based detection is therefore not subject to the same frame-based integration duty-cycle constraint.

Nevertheless, its response remains dependent on the temporal contrast threshold, photoreceptor bandwidth, pixel refractory period, noise, and available event readout bandwidth.

Importantly, event counts are not directly proportional to the number of detected photoelectrons. The ideal temporal integration model in Eq. (S9) is therefore used as a reference for evaluating relative signal retention, rather than as a physical model of event-based detection.

In Fig. 3 of the main manuscript, relative signal retention is referenced to $f_0 = 200$ Hz and compared with $100f_0/f$. The complementary normalized signal retention used here and in Supplementary Note 2 has an ideal benchmark of 100%. Experimental retention is derived from reconstructed signal amplitudes rather than photoelectron counts. Normalized retention values above 100% therefore do not imply enhanced photon collection efficiency.

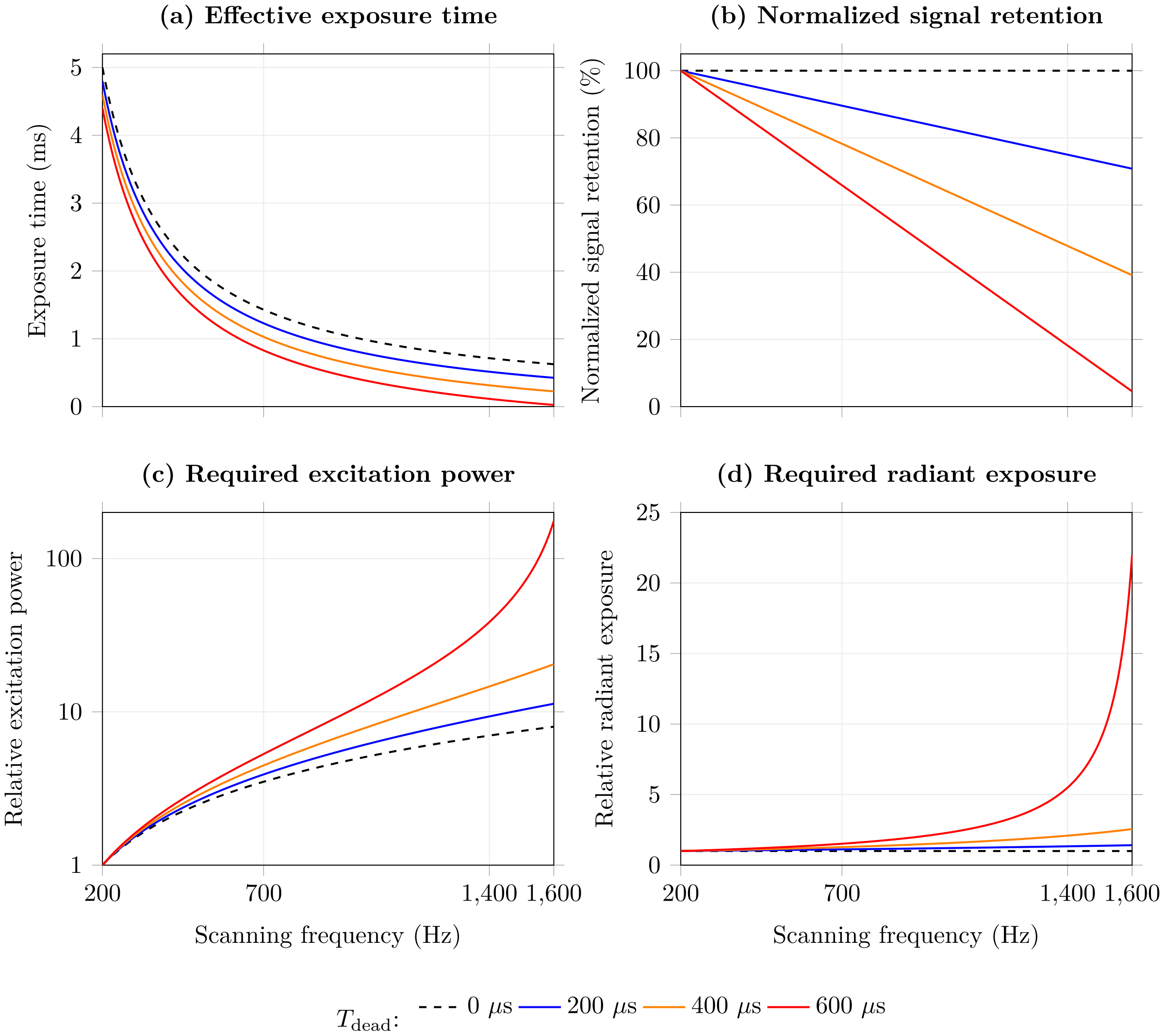


Supplementary Fig. S1: **Theoretical influence of frame-based acquisition overhead on fluorescence signal retention and excitation energy requirements.** (a) Effective exposure time as a function of scanning frequency. (b) Normalized fluorescence signal retention at constant excitation power, relative to ideal temporal integration (100%). (c) Relative excitation power required to maintain a constant number of detected photoelectrons per scanning position. (d) Relative spatially averaged radiant exposure per reconstructed image required to maintain constant detected photoelectron counts under continuous illumination. The reference frequency is $f_0 = 200$ Hz; quantities in (c) and (d) are normalized to their respective values at this frequency. The dashed black curves correspond to an ideal integrating detector with $T_{\text{dead}} = 0$, whereas the colored curves represent 200, 400, and 600 $\mu$s. The latter corresponds to the effective non-integrating interval implemented in the comparative acquisitions in Figs. 2 and 3 of the main manuscript. All curves are theoretical predictions rather than fits to experimental data.
