## Supplementary Note 2 for "Event-based multifocal structured illumination microscopy for accelerated low-power fluorescence imaging"

#### Characterization of fluorescence intensity encoding in event-based multifocal structured illumination microscopy

Supplementary Information for

*Event-based multifocal structured illumination microscopy for accelerated low-power fluorescence imaging*

#### 1 Objective

Unlike conventional integrating detectors, event cameras asynchronously encode relative changes in incident light intensity rather than directly measuring time-integrated photon counts. Consequently, the relationship between fluorescence intensity and the reconstructed event-based signal is not necessarily linear.

Nevertheless, an approximately linear intensity response may be obtained under specific illumination and acquisition conditions, allowing relative fluorescence intensity variations to be preserved.

To further characterize this behavior, we investigated the pixel-wise fluorescence intensity response of event-based multifocal structured illumination microscopy (EMSIM) across three excitation powers and four scanning frequencies.

We additionally distinguish within-image intensity fidelity from across-acquisition intensity consistency after frequency-dependent gain correction. Signal retention is treated as a descriptive metric, not a pass/fail criterion.

This analysis complements the quantitative imaging performance assessment presented in Fig. 3 of the main manuscript by providing access to the distribution of individual pixel intensities, their dispersion, and the evolution of nonlinear intensity compression with acquisition conditions.

#### 2 Image preprocessing and common reference

Conventional MSIM and EMSIM images were acquired at excitation powers of 256, 31.9, and 8.94 nW per focus, and scanning frequencies of 200, 700, 1400, and 1600 Hz. For continuous illumination, the spatially averaged radiant exposure per reconstructed image is

$$H_{P,f} = \frac{P N_{\text{scan}}}{f A_{\text{cell}}}, \tag{1}$$

where $P$ is the excitation power per focus, $N_{\text{scan}} = 400$ and $A_{\text{cell}} = (5.63\ \mu\text{m})^2$. The resulting exposures are listed in Supplementary Table S2. These estimates follow the excitation power convention defined in the Methods of the main manuscript and are independent of the detector integration duty cycle (Supplementary Note 1).

All images were spatially registered to ensure pixel-wise correspondence between the two detection modalities and across acquisition conditions.

For each reconstructed image, the mean intensity within a fixed background region was subtracted prior to spatial cropping. Identical background and cropping regions were used throughout the analysis.

A conventional MSIM image acquired at an excitation power of 31.9 nW per focus and a scanning frequency of 200 Hz was selected as the common fluorescence intensity reference, denoted by $I_{\text{ref}}(\mathbf{r})$, where $\mathbf{r}$ represents the spatial pixel coordinates.

A fixed binary cellular mask was applied to all registered images to restrict the analysis to cellular structures.

Pixels exhibiting non-finite intensity values in any of the investigated acquisition conditions, or negative background-subtracted reference intensities, were excluded from the analysis.

No additional spatial filtering was applied. All conditions originate from one field of view. The MSIM reference compared with itself is not an independent measurement; reference noise and residual registration errors may affect the comparison.

#### 2.1 Selection of the common intensity reference

To assess the suitability of the common fluorescence intensity reference, we compared the conventional MSIM acquisitions obtained at 31.9 and 256 nW per focus, both at a scanning frequency of 200 Hz.

Under a proportional fluorescence intensity response, the reconstructed signal is expected to increase by a factor of approximately eight, corresponding to the ratio between the two excitation powers. However, the experimental intensity-response curve exhibited pronounced compression at higher fluorescence intensities (Supplementary Fig. S2a).

The intensity-dependent gain, defined as the ratio between the median reconstructed signals at high and intermediate excitation powers, progressively decreased from approximately eight at low intensities to less than two at the upper end of the investigated intensity range (Supplementary Fig. S2b).

These observations motivated the selection of the intermediate-power acquisition as the common intensity reference for quantitative fluorescence analysis. The high-power acquisition was retained as the reference for structural fidelity assessment owing to its high structural visibility.

Although this comparison does not independently establish the absolute linearity of the intermediate-power acquisition, it reveals a substantial departure from proportional intensity scaling between the two acquisitions.

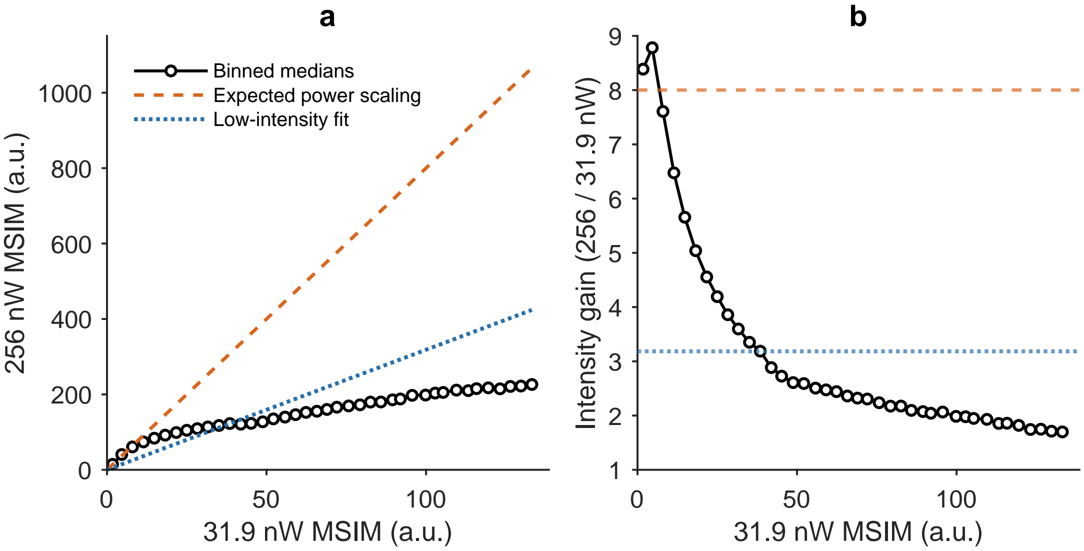


**Supplementary Fig. S2: Comparison of conventional MSIM reference acquisitions. (a)** Median reconstructed fluorescence signal at 256 nW per focus as a function of the corresponding signal at 31.9 nW per focus. The dashed line represents the expected proportional response based on the excitation power ratio, and the dotted line represents a proportional fit to the low-intensity region. **(b)** Intensity-dependent gain between the high- and intermediate-power acquisitions. The horizontal dashed line indicates the expected gain of approximately eight. The blue dotted line indicates the gain obtained from the proportional fit to the low-intensity region in panel (a). Both acquisitions were performed at 200 Hz on the same cellular field of view.

### 3 Pixel-wise intensity response

For each acquisition condition, the reconstructed EMSIM signal was evaluated as a function of the corresponding fluorescence intensity in the common conventional MSIM reference image.

The reference intensity range was divided into 40 equally spaced intervals, denoted by $\mathcal{B}_k$.

For each interval, the corresponding spatial pixel population was defined as

$$\Omega_k = \{\mathbf{r} \in \Omega : I_{\mathrm{ref}}(\mathbf{r}) \in \mathcal{B}_k\}, \tag{2}$$

where $\Omega$ denotes the common spatial selection obtained after masking and validity filtering.

Only intensity intervals containing at least four valid pixels were retained for this analysis.

The representative reference intensity associated with each interval was calculated as

$$x_k = \mathrm{median}_{\mathbf{r} \in \Omega_k} \left[ I_{\mathrm{ref}}(\mathbf{r}) \right]. \tag{3}$$

For an excitation power $P$ and scanning frequency $f$, the corresponding median EMSIM response was defined as

$$M_{P,f}(x_k) = \mathrm{median}_{\mathbf{r} \in \Omega_k} \left[ I_{\mathrm{EMSIM},P,f}(\mathbf{r}) \right]. \tag{4}$$

The 25th and 75th percentiles of the reconstructed signal were additionally calculated within each reference intensity interval to characterize the dispersion of individual pixel intensities around the median response.

### 4 Signal normalization

To enable comparison between scanning frequencies without independently rescaling each acquisition, the reconstructed signal was normalized using the corresponding response obtained at 200 Hz independently for each excitation power and detection modality. The equations below illustrate the EMSIM case; the same procedure was applied to MSIM in Fig. 3.

A common normalization intensity was defined within the retained reference intensity range as

$$x_{\mathrm{norm}} = x_{\mathrm{min}} + 0.8 \left( x_{\mathrm{max}} - x_{\mathrm{min}} \right), \tag{5}$$

where $x_{\mathrm{min}}$ and $x_{\mathrm{max}}$ correspond to the minimum and maximum retained median reference intensities, respectively.

The normalization factor associated with each excitation power was calculated by linear interpolation of the median response at 200 Hz:

$$A_P = M_{P,f_0}(x_{\mathrm{norm}}), \tag{6}$$

where $f_0 = 200$ Hz.

The normalized EMSIM signal was subsequently defined as

$$\widetilde{I}_{P,f}(\mathbf{r}) = \frac{I_{\mathrm{EMSIM},P,f}(\mathbf{r})}{A_P}. \tag{7}$$

The corresponding normalized median response was

$$\widetilde{M}_{P,f}(x_k) = \frac{M_{P,f}(x_k)}{A_P}. \tag{8}$$

This intensity normalization is distinct from the frequency-dependent normalization relative to ideal temporal integration introduced in Section 10.

The same normalization factor was applied to the individual pixel intensities, median responses, and percentile intervals.

Importantly, for a given excitation power, the normalization factor remained unchanged across all scanning frequencies, thereby preserving the relative evolution of the reconstructed signal amplitude.

Normalization was performed independently for each excitation power. Consequently, the normalized responses do not represent absolute fluorescence signal amplitudes across different excitation powers.

### 5 Two-dimensional pixel-density histograms

To visualize the relationship between the common reference fluorescence intensity and the reconstructed EMSIM signal, two-dimensional pixel-density histograms were generated using 150 intensity bins along each axis.

Each histogram bin represents the number of spatially corresponding pixels exhibiting a given combination of reference fluorescence intensity and normalized EMSIM signal.

The histogram density was displayed using a logarithmic transformation:

$$D_{i,j} = \log_{10}\left(N_{i,j} + 1\right), \tag{9}$$

where $N_{i,j}$ denotes the number of pixels within histogram bin $(i, j)$.

The median intensity response and its interquartile range were superimposed on each density histogram.

Identical intensity axes, histogram binning, and color scales were used across all displayed acquisition conditions.

To prevent extreme pixel intensities from dominating the displayed intensity range, common vertical axis limits were determined from the 0.1st and 99.9th percentiles of the normalized EMSIM intensity distributions and extended to include the interquartile ranges of the median responses.

This display procedure did not alter the pixel populations used for statistical analysis or model fitting.

### 6 Empirical intensity-response models

To characterize the evolution of the fluorescence intensity response with acquisition conditions, four empirical intensity-response models were considered. The proportional model is used for intensity-ratio fidelity in Fig. 3, whereas the affine, logarithmic and saturating exponential models characterize response shape in Supplementary Fig. S3 and Supplementary Table S2.

#### 6.1 Proportional model

The proportional model used in Fig. 3 of the main manuscript is

$$F_{\mathrm{prop}}(x) = gx, \qquad \widehat{g} = \frac{\sum_k x_k M_{D,P,f}(x_k)}{\sum_k x_k^2}. \tag{10}$$

Here $M_{D,P,f}$ denotes the unnormalized median response for modality $D$. The fit is constrained to pass through the origin. Display normalization changes the fitted gain but not the coefficient of determination. Unlike an affine fit, this model tests preservation of intensity ratios relative to the background-subtracted reference.

##### 6.2 Affine (linear) model

The linear model was defined as

$$F_{\text{lin}}(x) = ax + c, \tag{11}$$

where $a$ represents the response slope and $c$ is an additive offset.

This model describes an affine relationship between reference fluorescence intensity and reconstructed EMSIM signal. The fitted slope characterizes the response to intensity differences, while the offset accounts for an intensity-independent contribution.

##### 6.3 Logarithmic model

The logarithmic model was defined as

$$F_{\text{log}}(x) = a \ln(1 + bx) + c, \tag{12}$$

where $a$ is an amplitude coefficient, $b$ characterizes the response curvature, and $c$ is an additive offset.

This model describes a progressively compressive intensity response, consistent in form with the logarithmic intensity encoding principle of event-based detectors.

##### 6.4 Saturating exponential model

The saturating exponential model was defined as

$$F_{\text{sat}}(x) = a\,(1 - \exp(-bx)) + c, \tag{13}$$

where $a$ represents the response amplitude, $b$ characterizes the rate of intensity compression, and $c$ is an additive offset.

Unlike the logarithmic model, the saturating exponential model approaches a finite asymptotic response:

$$\lim_{x \to \infty} F_{\text{sat}}(x) = a + c. \tag{14}$$

Both nonlinear models approach a linear response in the limit of sufficiently small $bx$.

The models were used as empirical descriptions of the reconstructed EMSIM intensity response rather than as complete physical models of event generation or sensor saturation.

#### 7 Model fitting and goodness of fit

All models were fitted to the median intensity responses using least-squares minimization.

Each retained reference intensity interval was assigned an identical weight, independently of its pixel population.

The optimal model parameters $\boldsymbol{\theta}$ were obtained by minimizing

$$\widehat{\boldsymbol{\theta}} = \underset{\boldsymbol{\theta}}{\operatorname{argmin}} \sum_{k=1}^{K} \left[ \widetilde{M}_{P,f}(x_k) - F(x_k; \boldsymbol{\theta}) \right]^2, \tag{15}$$

where $K$ denotes the number of retained reference intensity intervals.

For the nonlinear models, the amplitude coefficient was constrained to be non-negative and the curvature coefficient was constrained to be positive. The additive offset remained unconstrained.

The goodness of fit was assessed using the centered coefficient of determination for all models, including the proportional fit:

$$R^2 = 1 - \frac{\sum_{k=1}^{K} \left[\widetilde{M}_{P,f}(x_k) - F(x_k; \widehat{\boldsymbol{\theta}})\right]^2}{\sum_{k=1}^{K} \left[\widetilde{M}_{P,f}(x_k) - \overline{M}_{P,f}\right]^2}, \tag{16}$$

where

$$\overline{M}_{P,f} = \frac{1}{K} \sum_{k=1}^{K} \widetilde{M}_{P,f}(x_k). \tag{17}$$

For a fit constrained through the origin, the centered $R^2$ can be negative when the residual sum of squares exceeds that of a constant-mean predictor. Such values are retained numerically.

The root-mean-square error (RMSE) was additionally calculated as

$$\mathrm{RMSE} = \sqrt{\frac{1}{K} \sum_{k=1}^{K} \left[\widetilde{M}_{P,f}(x_k) - F(x_k; \widehat{\boldsymbol{\theta}})\right]^2}. \tag{18}$$

In addition to the goodness of fit of the median intensity responses, the Pearson correlation coefficient (PCC) was calculated directly from the individual spatially corresponding pixel intensities:

$$\rho_{P,f} = \mathrm{corr}\left(I_{\mathrm{ref}}(\mathbf{r}), \widetilde{I}_{P,f}(\mathbf{r})\right), \qquad \mathbf{r} \in \Omega. \tag{19}$$

This complementary metric characterizes pixel-level intensity correspondence rather than the linearity of the median response alone. The reference image differs from the high-power reference used for structural fidelity in Fig. 2 of the main manuscript; the PCC values are therefore not directly interchangeable.

### 8 Experimental results

#### 8.1 High excitation power

At the highest excitation power (256 nW per focus) and a scanning frequency of 200 Hz, EMSIM exhibits a strongly nonlinear intensity response [Supplementary Fig. S3(a)].

The reconstructed signal initially increases rapidly with reference fluorescence intensity before approaching a plateau.

Under these acquisition conditions, the saturating exponential model provides a substantially better description of the median intensity response ($R^2 = 0.950$) than the logarithmic ($R^2 = 0.663$) and affine ($R^2 = 0.233$) models.

Increasing the scanning frequency progressively reduces the observed intensity compression [Supplementary Fig. S3 (d,g,j)].

The coefficient of determination of the affine fit increases from 0.233 at 200 Hz to 0.844, 0.941, and 0.953 at 700, 1400, and 1600 Hz, respectively.

Although residual intensity compression remains visible at 700 Hz, the response becomes increasingly linear at higher scanning frequencies.

The pixel-wise Pearson correlation coefficient also increases from 0.649 at 200 Hz to 0.848 at 1600 Hz.

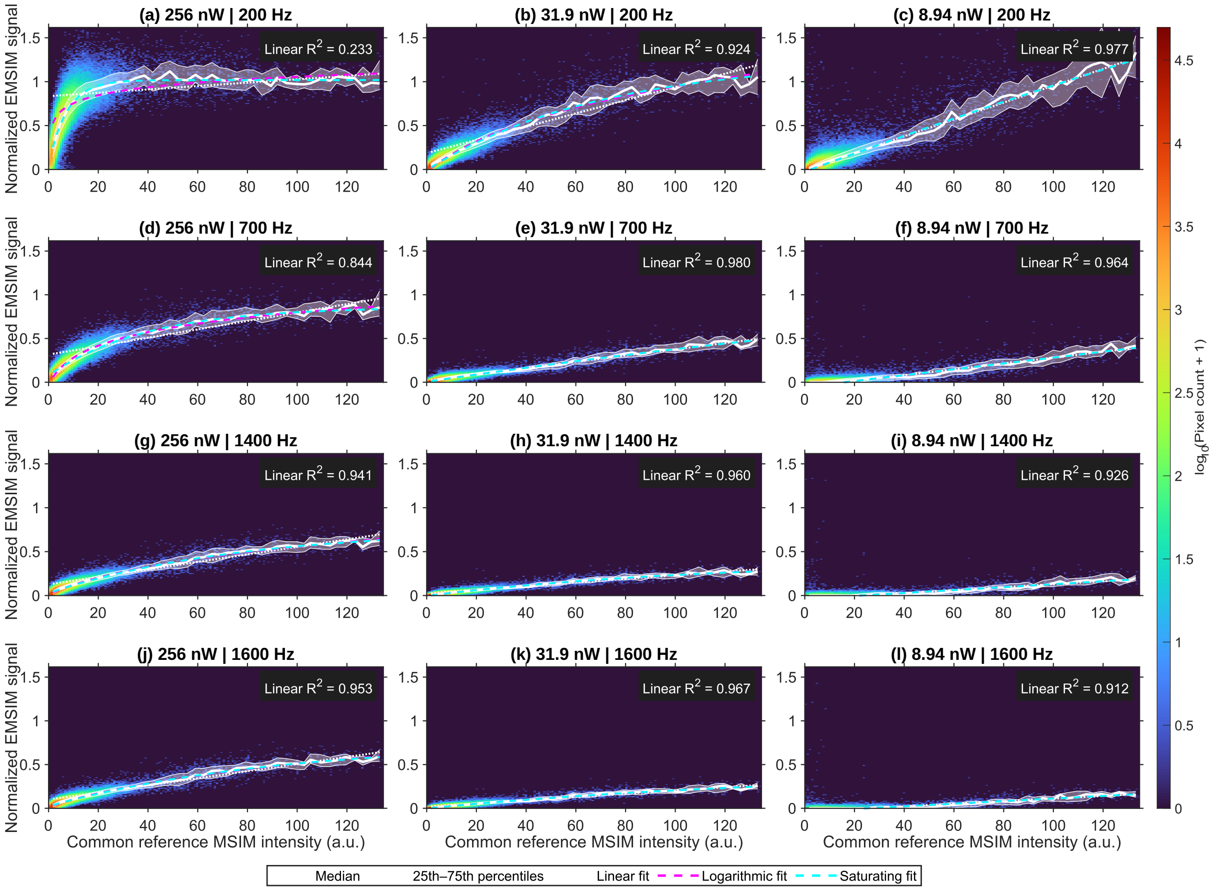



**Supplementary Fig. S3: Dependence of EMSIM fluorescence intensity encoding on excitation power and scanning frequency.** Two-dimensional pixel-density histograms of the normalized EMSIM signal as a function of the common background-corrected conventional MSIM reference intensity, acquired at 31.9 nW per focus and 200 Hz. Each column corresponds to a different excitation power per focus (256, 31.9, and 8.94 nW, from left to right). **(a–c)** Intensity responses at 200 Hz. **(d–f)** Intensity responses at 700 Hz. **(g–i)** Intensity responses at 1400 Hz. **(j–l)** Intensity responses at 1600 Hz. The corresponding radiant exposures per reconstructed image, in mJ $cm^{-2}$ and in column order, are approximately (1613, 202, 56.4) at 200 Hz, (461, 57.6, 16.1) at 700 Hz, (230, 28.8, 8.06) at 1400 Hz, and (202, 25.2, 7.05) at 1600 Hz. The color scale represents $\log_{10}(N + 1)$, where $N$ is the number of pixels within each two-dimensional histogram bin. The solid white line represents the median EMSIM response, and the shaded region indicates the 25th–75th percentile interval of the pixel intensities within each reference intensity interval. White dotted, magenta dashed, and cyan dashed lines represent affine, logarithmic, and saturating exponential fits to the median intensity response, respectively. The coefficient of determination ($R^2$) of the affine fit is indicated in each panel. For each excitation power, the EMSIM signal is normalized to the corresponding response at 200 Hz, using the normalization procedure described in Section 4. Identical axis limits, histogram binning, and color scales are used across all panels to facilitate comparison of intensity compression, response linearity, and relative signal retention. Since normalization is performed independently for each excitation power, normalized signal amplitudes should be compared across scanning frequencies within each column, rather than directly between columns.

These observations demonstrate that increasing the scanning frequency can improve the linearity of the reconstructed EMSIM signal under illumination conditions associated with pronounced intensity compression at lower scanning frequencies.

#### 8.2 Intermediate excitation power

At an excitation power of 31.9 nW per focus, EMSIM exhibits an approximately linear intensity response across the entire investigated scanning frequency range [Supplementary Fig. S3 (b,e,h,k)].

Although moderate intensity compression remains visible at 200 Hz, the coefficient of determination of the affine fit remains above 0.92 across all investigated scanning frequencies.

At scanning frequencies of 700, 1400, and 1600 Hz, the affine fit achieves $R^2$ values of 0.980, 0.960, and 0.967, respectively.

Furthermore, the pixel-wise Pearson correlation coefficient remains above 0.85 throughout the investigated scanning frequency range.

These results indicate that this intermediate excitation power provides a favorable combination of response linearity, pixel-level intensity correspondence, and relative signal retention.

#### 8.3 Low excitation power

At the lowest excitation power (8.94 nW per focus), the affine, logarithmic, and saturating exponential models provide nearly identical descriptions of the median intensity response [Supplementary Fig. S3 (c,f,i,l)].

The coefficient of determination of the affine fit remains above 0.91 across all investigated scanning frequencies.

Nevertheless, increasing the scanning frequency leads to a progressive reduction in reconstructed signal amplitude and pixel-level intensity correspondence.

The pixel-wise Pearson correlation coefficient decreases from 0.557 at 200 Hz to 0.322 at 1600 Hz.

Furthermore, at high scanning frequencies, the median response exhibits a region of reduced sensitivity to weak fluorescence intensities, suggesting an effective detection threshold.

These observations illustrate that an approximately linear median intensity response does not necessarily imply accurate fluorescence intensity measurements at the individual pixel level, particularly under extremely low-power and high-speed acquisition conditions.

### 9 Comparison across acquisition conditions

**Supplementary Table S2: Comparison of empirical fluorescence intensity-response models across acquisition conditions.** Coefficients of determination are calculated from fits to the median intensity responses. The Pearson correlation coefficient (PCC) is calculated directly from individual spatially corresponding pixel intensities. Exposure denotes the spatially averaged radiant exposure per reconstructed image, calculated using Eq. (1).

| Power per focus (nW) | Frequency (Hz) | Exposure ($mJ/cm^2$) | Coefficient of determination ($R^2$) | | | Pixel-wise PCC |
| --- | --- | --- | --- | --- | --- | --- |
| | | | Affine | Logarithmic | Saturating | |
| 256 | 200 | 1613 | 0.2335 | 0.6627 | 0.9496 | 0.6487 |
| | 700 | 461 | 0.8445 | 0.9878 | 0.9875 | 0.8312 |
| | 1400 | 230 | 0.9407 | 0.9881 | 0.9909 | 0.8527 |
| | 1600 | 202 | 0.9528 | 0.9870 | 0.9891 | 0.8483 |
| 31.9 | 200 | 202 | 0.9238 | 0.9791 | 0.9844 | 0.8890 |
| | 700 | 57.6 | 0.9801 | 0.9821 | 0.9823 | 0.8680 |
| | 1400 | 28.8 | 0.9598 | 0.9818 | 0.9837 | 0.8660 |
| | 1600 | 25.2 | 0.9665 | 0.9793 | 0.9800 | 0.8537 |
| 8.94 | 200 | 56.4 | 0.9766 | 0.9771 | 0.9772 | 0.5570 |
| | 700 | 16.1 | 0.9639 | 0.9639 | 0.9639 | 0.4585 |
| | 1400 | 8.06 | 0.9262 | 0.9262 | 0.9262 | 0.3669 |
| | 1600 | 7.05 | 0.9116 | 0.9116 | 0.9116 | 0.3218 |

Supplementary Table S2 summarizes the goodness of fit of the three empirical intensity-response models and the corresponding pixel-wise Pearson correlation coefficients across all investigated acquisition conditions.

The results indicate a progressive transition from strongly compressive intensity encoding at high excitation power and low scanning frequency toward approximately linear intensity encoding as the excitation power decreases or the scanning frequency increases.

However, at the lowest excitation power, the preservation of an approximately linear median intensity response is accompanied by a progressive deterioration of pixel-level intensity correspondence and a reduction in reconstructed signal amplitude as the scanning frequency increases.

### 10 Robustness of the signal retention analysis

The relative signal retention presented in Fig. 3 of the main manuscript was evaluated at $x_{\mathrm{norm}}$ (Section 4), relative to the corresponding response at 200 Hz. Although this approach provides a straightforward measure of reconstructed signal amplitude, its numerical value may depend on the selected reference intensity, particularly when the intensity response is nonlinear.

To investigate the robustness of this analysis, we compared four complementary retention metrics derived from the median intensity-response curves of conventional MSIM and EMSIM.

#### 10.1 Analysis parameters

The same reconstructed images, common MSIM reference, background subtraction regions, spatial cropping, and cellular mask were used for this complementary analysis.

The reference intensity range was divided into 40 intervals, with a minimum population of four valid pixels per interval. All 40 intensity intervals were retained across the investigated acquisition conditions, resulting in a common median reference intensity range extending from approximately 1.74 to 133.2 a.u.

For the point-based retention metrics, the reference intensity was fixed at

$$x_* = 100 \text{ a.u.}, \tag{20}$$

corresponding to approximately 75% of the retained reference intensity range.

The fixed evaluation intensity $x_*$ is distinct from $x_{\mathrm{norm}}$ used in Section 4. These analysis parameters were selected to assess the robustness of the conclusions presented in Fig. 3 of the main manuscript rather than to reproduce its numerical values exactly.

For clarity, the median intensity response is hereafter denoted by $M_{D,P,f}(x)$, where $D$ identifies the detection modality, $P$ the excitation power per focus, and $f$ the scanning frequency.

All retention metrics were calculated independently for each excitation power and detection modality relative to the corresponding acquisition at $f_0 = 200$ Hz and expressed as percentages.

#### 10.2 Interpolated amplitude retention

The first metric follows the approach used in the main manuscript. The reconstructed signal amplitude was evaluated by linear interpolation of the experimental median intensity-response curve at the fixed reference intensity $x_*$.

The corresponding relative signal retention was defined as

$$S_{\mathrm{interp}}(f) = 100 \, \frac{M_{D,P,f}(x_*)}{M_{D,P,f_0}(x_*)}. \tag{21}$$

This metric does not require an assumed functional form for the intensity response but remains dependent on the selected reference intensity.

#### 10.3 Linear-fit amplitude retention

To reduce the influence of local fluctuations in the experimental median intensity-response curves, a second metric was derived from the linear fits.

For each acquisition condition, the median intensity response was approximated by

$$F_{D,P,f}(x) = a_{D,P,f} x + c_{D,P,f}. \tag{22}$$

The fitted signal amplitude was evaluated at the same reference intensity $x_*$, yielding

$$S_{\mathrm{fit}}(f) = 100 \, \frac{a_{D,P,f} x_* + c_{D,P,f}}{a_{D,P,f_0} x_* + c_{D,P,f_0}}. \tag{23}$$

Unlike direct interpolation, this metric incorporates information from the entire retained intensity range through the linear regression. Its relevance, however, depends on the adequacy of the linear model for describing the experimental response.

#### 10.4 Integrated intensity-response retention

To obtain a measure independent of the selection of a particular reference intensity, a third metric was calculated from the area under the experimental median intensity-response curve (AUC).

The integrated intensity response was defined as

$$A_{D,P,f} = \int_{x_{\mathrm{min}}}^{x_{\mathrm{max}}} M_{D,P,f}(x) \, \mathrm{d}x, \tag{24}$$

where $x_{\mathrm{min}}$ and $x_{\mathrm{max}}$ define the common retained reference intensity range.

Numerical integration was performed using the trapezoidal rule:

$$A_{D,P,f} = \sum_{k=1}^{K-1} \frac{M_{D,P,f}(x_k) + M_{D,P,f}(x_{k+1})}{2} (x_{k+1} - x_k). \tag{25}$$

The corresponding retention metric was defined as

$$S_{\mathrm{AUC}}(f) = 100\,\frac{A_{D,P,f}}{A_{D,P,f_0}}. \tag{26}$$

This metric incorporates the reconstructed signal amplitude across the entire retained reference intensity range without assuming a linear intensity response.

The integration was performed over reference intensity rather than over spatial pixel coordinates. Consequently, this metric characterizes the integrated intensity response rather than the total reconstructed fluorescence signal within the image.

#### 10.5 Differential response gain retention

Finally, the evolution of the differential response gain was investigated independently of the reconstructed signal amplitude.

For an approximately linear intensity response, the slope of the linear fit characterizes the change in reconstructed signal associated with a change in reference fluorescence intensity.

The relative differential response gain was therefore defined as

$$S_{\mathrm{slope}}(f) = 100\,\frac{a_{D,P,f}}{a_{D,P,f_0}}. \tag{27}$$

Unlike the three preceding metrics, this quantity is independent of the additive offset of the linear fit.

For nonlinear intensity responses, the fitted slope represents an effective response gain over the investigated intensity range rather than a local differential gain.

Consequently, slope retention characterizes the preservation of fluorescence intensity differences rather than the preservation of the reconstructed signal amplitude itself.

#### 10.6 Comparison with ideal temporal integration

For an ideal linear integrating detector, assuming a constant incident fluorescence photon flux, negligible acquisition dead time, and an integration time equal to the scanning period, the reconstructed signal is expected to scale inversely with the scanning frequency:

$$S_{\mathrm{ideal}}(f) = 100\frac{f_0}{f}. \tag{28}$$

Under these assumptions, the entire intensity-response curve scales by the same factor. Consequently, all four retention metrics are expected to follow the same theoretical dependence.

This relationship provides a common benchmark for comparing the experimental results rather than a physical model of event-based detection. Retention above this benchmark does not imply that more fluorescence photons are collected than by an ideal integrating detector, because the reconstructed event-based signal is not a direct measure of integrated photon flux.

All retention metrics are expressed as percentages. Supplementary Fig. S4 shows retention relative to the corresponding acquisition at 200 Hz. For comparison with Supplementary Note 1, the normalized retention for each metric $m$ is defined as

$$S_{\mathrm{norm},m}(f) = \frac{f}{f_0} S_m(f). \tag{29}$$

At fixed excitation power and unchanged scanning geometry, Eq. (1) gives $H_{P,f}/H_{P,f_0} = f_0/f$. Consequently,

$$S_{\mathrm{norm},m}(f) = \frac{S_m(f)}{H_{P,f}/H_{P,f_0}}. \tag{30}$$

Ideal temporal integration therefore corresponds to $S_{\mathrm{norm},m}(f) = 100\%$. This quantity describes relative reconstructed response per unit incident radiant exposure, normalized to the corresponding acquisition at 200 Hz. It does not measure absolute photon efficiency, and neither representation defines a quantitative operating regime.

#### 10.7 Experimental comparison of retention metrics

##### 10.7.1 Amplitude-based retention metrics

The three amplitude-based metrics exhibit consistent trends across the investigated excitation powers and scanning frequencies [Supplementary Fig. S4 (a–i)].

At the highest excitation power (256 nW per focus), EMSIM maintained signal retention above the ideal temporal integration benchmark at all investigated scanning frequencies above 200 Hz, irrespective of the amplitude-based metric considered.

At 1,600 Hz, interpolated amplitude, fitted amplitude, and integrated intensity-response retention were 52.51%, 49.24%, and 38.48%, respectively, compared with 0.51%, 0.59%, and 0.50% for conventional MSIM.

Although integration over the entire intensity range provides a lower retention estimate for EMSIM, all three metrics remain substantially above the ideal integration benchmark of 12.5%.

The differences between the three metrics are consistent with the evolution of the nonlinear intensity-response shape with scanning frequency at this excitation power.

At the intermediate excitation power (31.9 nW per focus), the three amplitude-based metrics exhibit particularly close agreement.

At 1,600 Hz (25.2 mJ $\mathrm{cm}^{-2}$ per reconstructed image), the corresponding EMSIM retention values were 20.77%, 21.62%, and 20.52%, differing by approximately one percentage point.

These correspond to normalized retention values of 166.2%, 173.0%, and 164.2%, respectively, exceeding the ideal integration benchmark by a factor of approximately 1.6–1.7, whereas the corresponding conventional MSIM values remain close to zero.

The close agreement between the point-based and integrated retention metrics demonstrates that the favorable relative signal retention observed at this excitation power is not restricted to a particular method of evaluating the intensity-response curve.

At the lowest excitation power (8.94 nW per focus), the EMSIM retention values obtained at 1,600 Hz were 11.22%, 11.70%, and 9.83%, respectively.

Although these values fall below the ideal integration benchmark, they remain higher than those obtained with conventional MSIM.

The integrated intensity-response metric falls below the ideal integration benchmark at all investigated scanning frequencies above 200 Hz at this excitation power.

The small negative retention values observed for conventional MSIM under some acquisition conditions arise from background-subtracted responses or negative fitted slopes. They are consistent with a weak or poorly recovered intensity response. They do not represent negative physical fluorescence emission.

##### 10.7.2 Differential response gain

The slope-based metric reveals a distinct behavior at the highest excitation power [Supplementary Fig. S4 (j–l)].

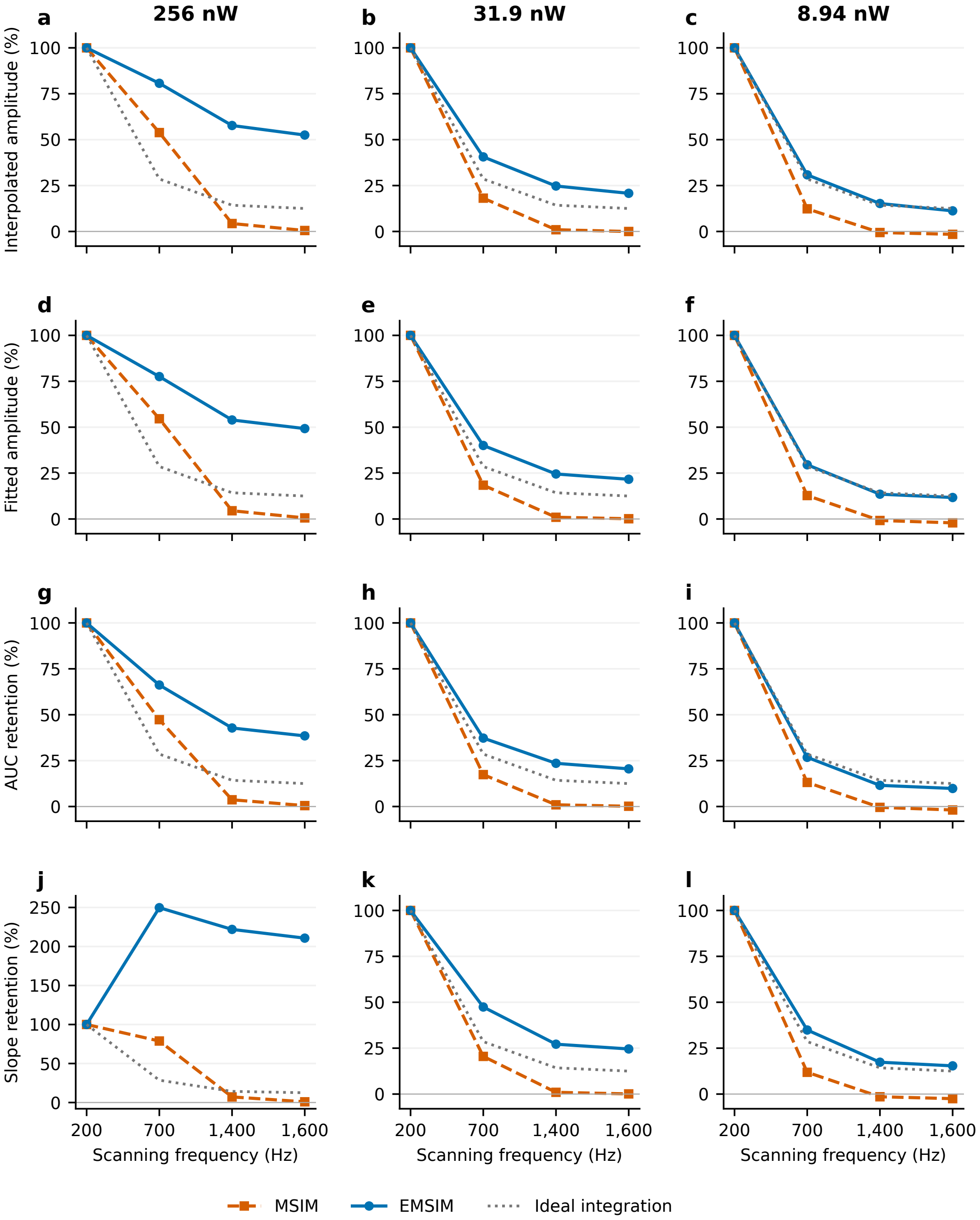



**Supplementary Fig. S4: Robustness of the relative signal retention analysis using complementary intensity-response metrics.** Each column corresponds to a different excitation power per focus (256 nW, 31.9 nW, and 8.94 nW). **(a–c)** Interpolated signal amplitude retention evaluated at a fixed reference intensity of 100 a.u. **(d–f)** Fitted signal amplitude retention obtained from linear fits evaluated at the same reference intensity. **(g–i)** Integrated intensity-response retention calculated from the area under the experimental median intensity-response curves over the common reference intensity range. **(j–l)** Differential response gain retention calculated from the slopes of the linear fits. All metrics were normalized independently for each excitation power and detection modality to their corresponding values at 200 Hz. Solid blue and dashed orange curves represent EMSIM and conventional MSIM, respectively. The gray dotted curves indicate the theoretical decrease expected from ideal temporal integration ($100f_0/f$, expressed as a percentage). Negative values resulting from background subtraction or negative fitted slopes were retained without truncation.

At 256 nW per focus, the effective response gain of EMSIM increased to approximately 250% of its reference value at 700 Hz and remained above 210% at 1,600 Hz.

This increase occurs despite a progressive reduction in reconstructed signal amplitude.

As shown in Supplementary Fig. S3, the EMSIM intensity response at 200 Hz is strongly compressive under these illumination conditions.

Increasing the scanning frequency reduces this compression, resulting in a steeper effective intensity response despite a lower overall reconstructed signal.

The increase in slope retention therefore reflects a recovery of differential response gain relative to the strongly compressed reference response rather than an increase in reconstructed fluorescence signal amplitude.

At 31.9 nW per focus, where the intensity response is approximately linear across all investigated scanning frequencies, slope retention follows a trend similar to that of the amplitude-based metrics.

At 8.94 nW per focus, slope retention remains above the ideal integration benchmark across all investigated scanning frequencies, reaching 15.37% at 1,600 Hz.

Nevertheless, the corresponding amplitude-based retention metrics fall below the theoretical benchmark at the highest scanning frequency.

These observations illustrate that the preservation of differential response gain does not necessarily imply equivalent preservation of reconstructed signal amplitude.

Consequently, slope retention provides complementary information but cannot directly replace amplitude retention when assessing reconstructed signal amplitude.

### 11 Complementary measures of within-image intensity fidelity

For both modalities, proportional and affine fits were evaluated on the same median bins and on individual corresponding pixels. The pixel-wise PCC is insensitive to positive global gain and additive offset, but is sensitive to noise and nonlinear response. The affine offset was additionally expressed relative to the measured response range, $c/(\max y - \min y)$, where $y$ denotes the fitted data. The residual pixel error after correction by the measured pixel-wise proportional gain was normalized to the RMS reference intensity. These continuous metrics are summarized in Supplementary Fig. S5. No arbitrary threshold was used to classify acquisition conditions.

At 31.9 nW per focus, EMSIM maintains proportional median $R^2$ values of approximately 0.83–0.98 and pixel-wise PCC values of 0.854–0.889. In contrast, MSIM at 1,400 Hz retains a median proportional $R^2$ of approximately 0.89 despite a PCC of only 0.126. At 8.94 nW and 1,600 Hz, EMSIM retains a median proportional $R^2$ of approximately 0.82 but a PCC of only 0.322. These examples demonstrate why median proportionality and local intensity correspondence must be considered jointly.

### 12 Frequency-dependent gain modelling

At 31.9 nW per focus, gains were estimated independently from the unnormalized median responses and from all valid pixels:

$$g_{\mathrm{med}}(f) = \frac{\sum_k x_k M_{D,P,f}(x_k)}{\sum_k x_k^2}, \tag{31}$$

$$g_{\mathrm{pix}}(f) = \frac{\sum_{\mathbf{r}\in\Omega} I_{\mathrm{ref}}(\mathbf{r}) I_{D,P,f}(\mathbf{r})}{\sum_{\mathbf{r}\in\Omega} I_{\mathrm{ref}}(\mathbf{r})^2}. \tag{32}$$

The first estimator weights intensity bins equally, whereas the second weights individual pixels equally. The latter therefore depends on the distribution of pixel intensities. Both gains were fitted

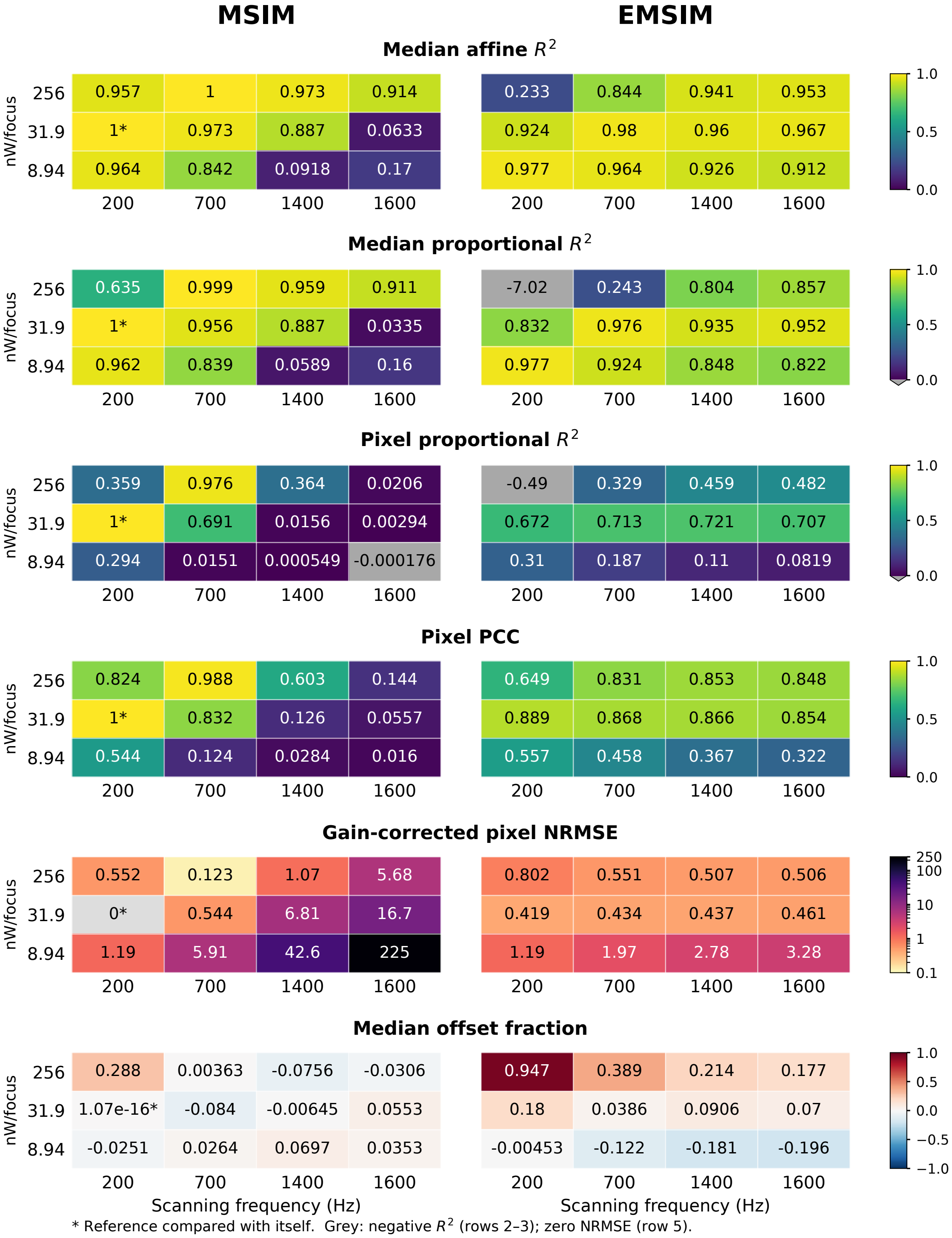



**Supplementary Fig. S5: Continuous measures of intensity fidelity.** From top to bottom: median affine $R^2$, median proportional $R^2$, pixel proportional $R^2$, pixel PCC, pixel NRMSE after correction by the measured pixel proportional gain, and median affine offset relative to the median response range. Columns show MSIM and EMSIM. Identical color scales are used for MSIM and EMSIM within each metric. The coefficient of determination and PCC are displayed on a scale from 0 to 1, with negative $R^2$ values indicated in grey. The gain-corrected NRMSE is displayed on a logarithmic scale, with zero indicated in grey. The offset fraction is represented using a diverging color scale centered on zero. Numerical annotations retain the original metric values, including negative values. Asterisks indicate the reference image compared with itself.

using ordinary least squares in logarithmic coordinates:

$$\log g(f) = \log g_0 - \beta \log(f/f_0), \qquad f_0 = 200 \text{ Hz}. \tag{33}$$

Only positive finite gains are eligible for logarithmic fitting. All four gains were positive for the intermediate-power dataset. The ideal integrating-detector scaling, $\beta = 1$, was used as a descriptive comparator, not a physical model of event generation.

### 13 Leave-one-frequency-out assessment

For each frequency $f_i$, the model was refitted using the other three frequencies to predict $\widehat{g}_{-i}(f_i)$. The corrected image and median response were obtained by division by this predicted gain, without using the measured gain at $f_i$ to fit its own correction. This procedure assesses prediction at an omitted frequency within the same dataset, rather than independent experimental validation. The common reference image and spatial selection were nevertheless shared across folds. In particular, holding out the MSIM reference frequency does not make the reference image independent.

Gain prediction was evaluated using the ratio $q_i = g(f_i)/\widehat{g}_{-i}(f_i)$, with maximum relative deviation defined as $100 \max_i |q_i - 1|$. For comparison, an ideal inverse-frequency model was fitted to the same three training gains in log space with exponent fixed to unity.

The residual errors were quantified relative to the RMS reference intensity:

$$E_{\text{med}}(f_i) = \sqrt{\frac{\sum_k [M_{D,P,f_i}(x_k)/\widehat{g}_{-i}(f_i) - x_k]^2}{\sum_k x_k^2}}, \tag{34}$$

$$E_{\text{pix}}(f_i) = \sqrt{\frac{\sum_{\mathbf{r}\in\Omega} [I_{D,P,f_i}(\mathbf{r})/\widehat{g}_{-i}(f_i) - I_{\text{ref}}(\mathbf{r})]^2}{\sum_{\mathbf{r}\in\Omega} I_{\text{ref}}(\mathbf{r})^2}}. \tag{35}$$

These errors measure agreement with the reference, not absolute radiometric accuracy. Shaded intervals in the response plots represent the interquartile range of pixel intensities within each bin, not confidence intervals.

### 14 Comparison of median- and pixel-based correction

The full-model exponents for EMSIM were 0.736 and 0.831 for median- and pixel-based gains, respectively, compared with 2.869 and 2.447 for MSIM. EMSIM median-based gain prediction yielded ratios between 0.978 and 1.030, corresponding to a maximum deviation of 3.0%. The median response NRMSE ranged from 7.5% to 17.3%, while pixel NRMSE ranged from 61.1% to 90.1%. Pixel-based correction reduced pixel NRMSE to 40.5–58.9%, but increased median response NRMSE to 20.1–29.4%. Thus the two estimators optimize different aspects of intensity agreement.

For MSIM, neither estimator yielded stable predictions over the complete frequency range. At 1,400 and 1,600 Hz, the low PCC indicates that a scalar gain correction cannot recover the lost spatial intensity information. The large extrapolation errors when holding out 200 Hz further indicate that a single empirical power law is inadequate for these MSIM data.

**Supplementary Table S3: Held-out gain prediction and corrected intensity errors at 31.9 nW per focus.** Errors are RMS-reference-normalized fractions.

| Modality | Estimator | Hz | $q_i$ | $E_{\text{med}}$ | $E_{\text{pix}}$ |
| --- | --- | ---: | ---: | ---: | ---: |
| MSIM | Median | 200 | 0.006137 | 0.9939 | 0.9939 |
| MSIM | Median | 700 | 5.958 | 5.009 | 4.833 |
| MSIM | Median | 1400 | 1.814 | 0.8782 | 16.47 |
| MSIM | Median | 1600 | 0.1194 | 0.8928 | 7.045 |
| MSIM | Pixel | 200 | 0.04455 | 0.9555 | 0.9555 |
| MSIM | Pixel | 700 | 3.095 | 2.727 | 2.688 |
| MSIM | Pixel | 1400 | 1.062 | 0.2467 | 7.242 |
| MSIM | Pixel | 1600 | 0.3635 | 0.906 | 6.087 |
| EMSIM | Median | 200 | 1.02 | 0.1727 | 0.9013 |
| EMSIM | Median | 700 | 0.989 | 0.07461 | 0.6106 |
| EMSIM | Median | 1400 | 1.03 | 0.1216 | 0.6859 |
| EMSIM | Median | 1600 | 0.9784 | 0.1014 | 0.6249 |
| EMSIM | Pixel | 200 | 1.26 | 0.2392 | 0.5889 |
| EMSIM | Pixel | 700 | 0.9101 | 0.2937 | 0.4055 |
| EMSIM | Pixel | 1400 | 1.077 | 0.2011 | 0.4775 |
| EMSIM | Pixel | 1600 | 1.001 | 0.2289 | 0.4608 |

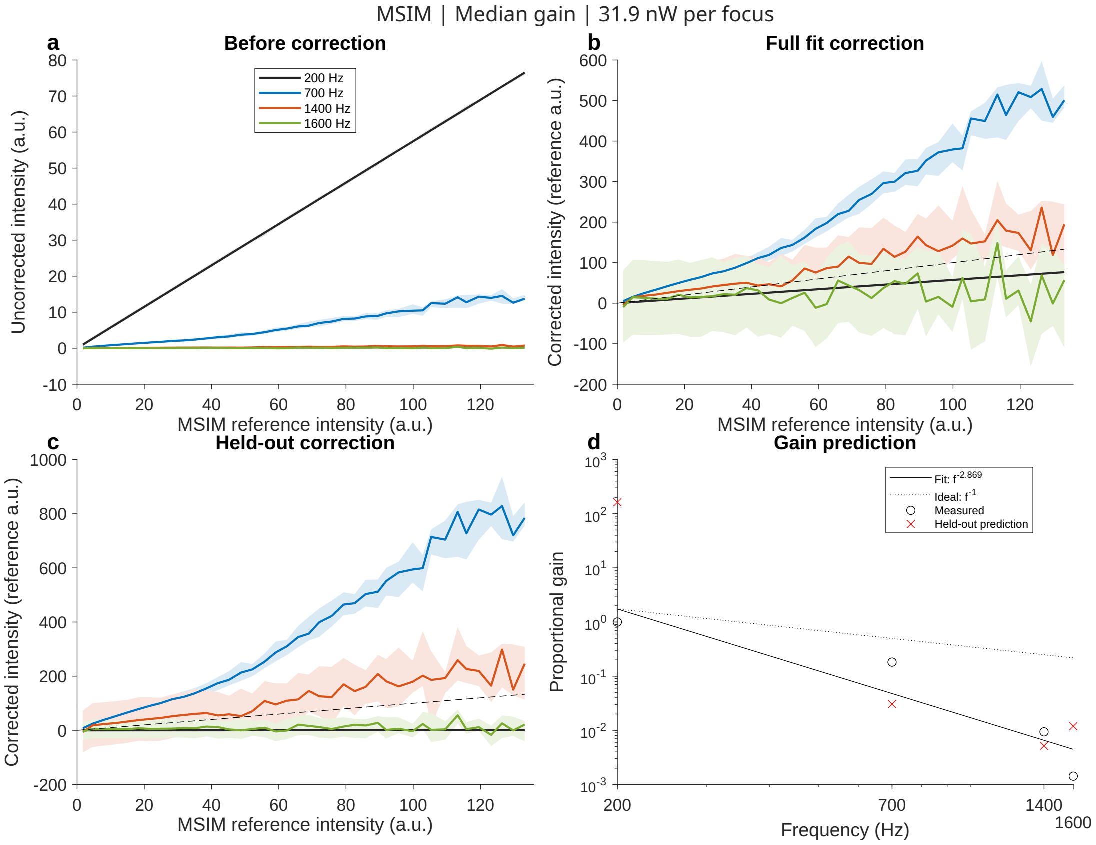


**Supplementary Fig. S6: Frequency-dependent correction: MSIM / median gain.** Responses before correction (one common display scale), after full-model correction, and after leave-one-frequency-out correction; measured and predicted gains. Shading indicates the interquartile range. The identity line denotes agreement with the reference. The inverse-frequency curve uses the full-fit baseline.

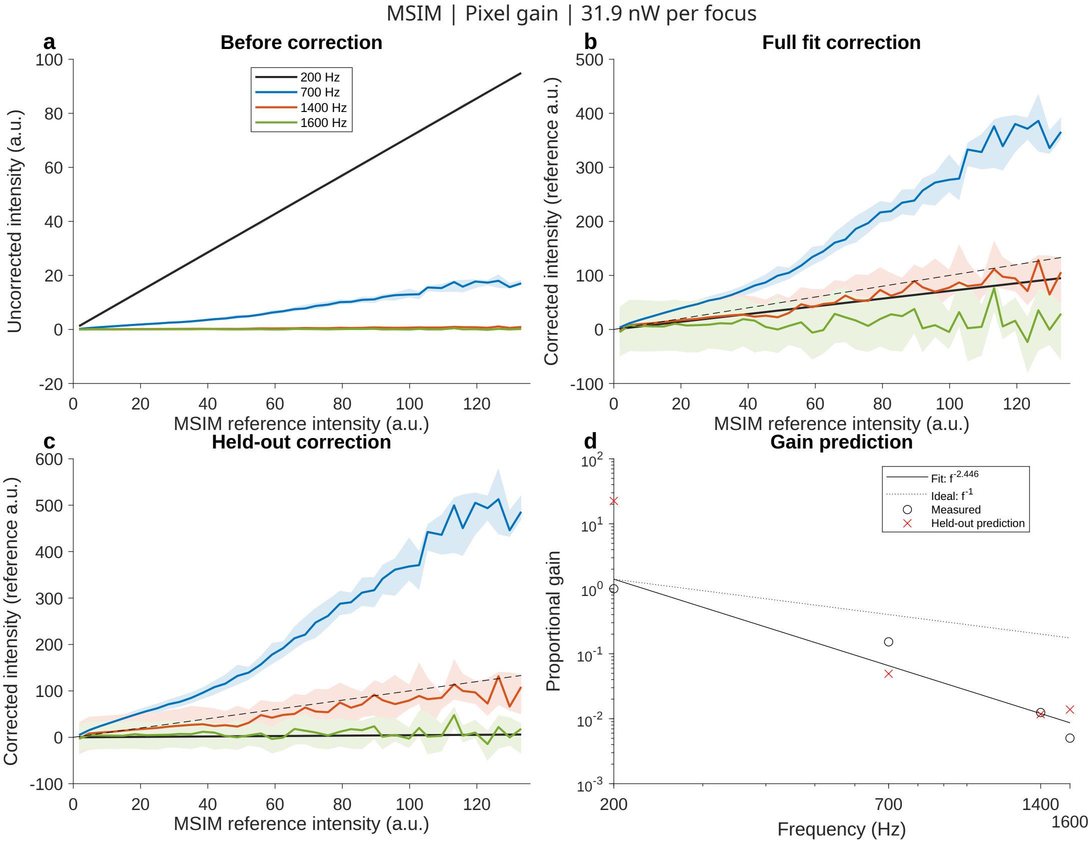



**Supplementary Fig. S7: Frequency-dependent correction: MSIM / pixel gain.** Responses before correction (one common display scale), after full-model correction, and after leave-one-frequency-out correction; measured and predicted gains. Shading indicates the interquartile range. The identity line denotes agreement with the reference. The inverse-frequency curve uses the full-fit baseline.

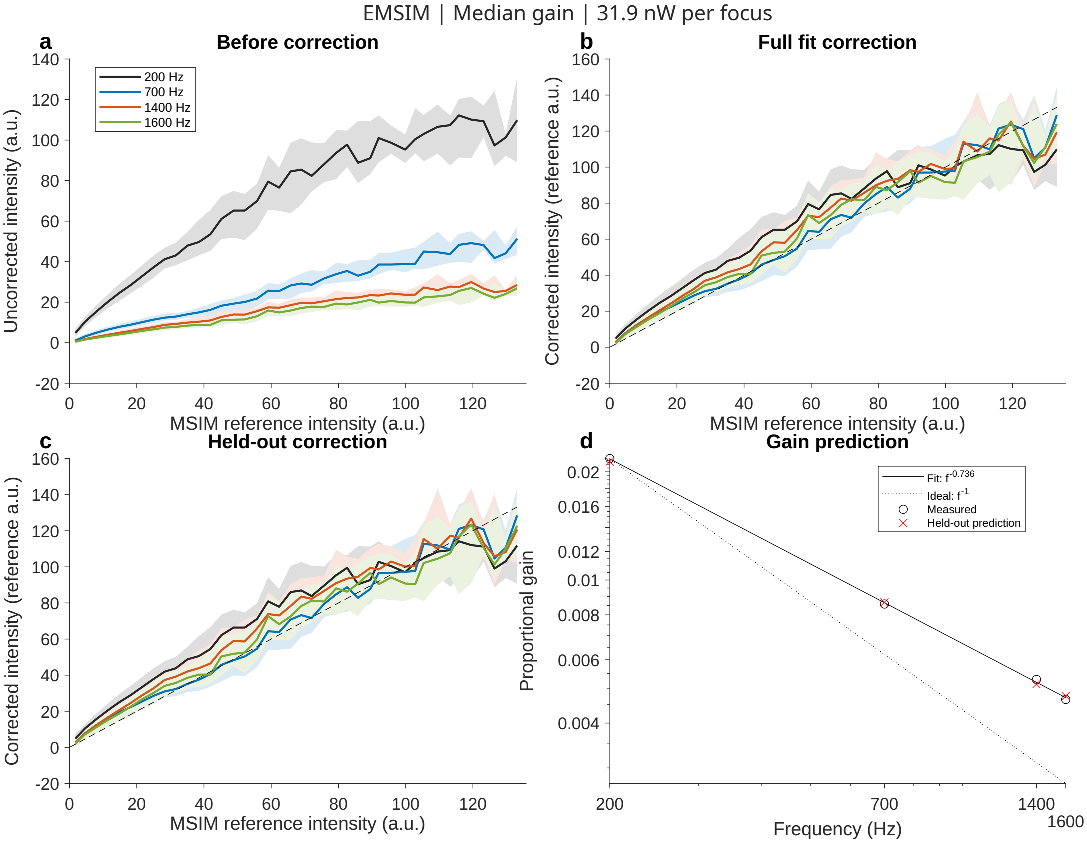


**Supplementary Fig. S8: Frequency-dependent correction: EMSIM / median gain.** Responses before correction (one common display scale), after full-model correction, and after leave-one-frequency-out correction; measured and predicted gains. Shading indicates the interquartile range. The identity line denotes agreement with the reference. The inverse-frequency curve uses the full-fit baseline.

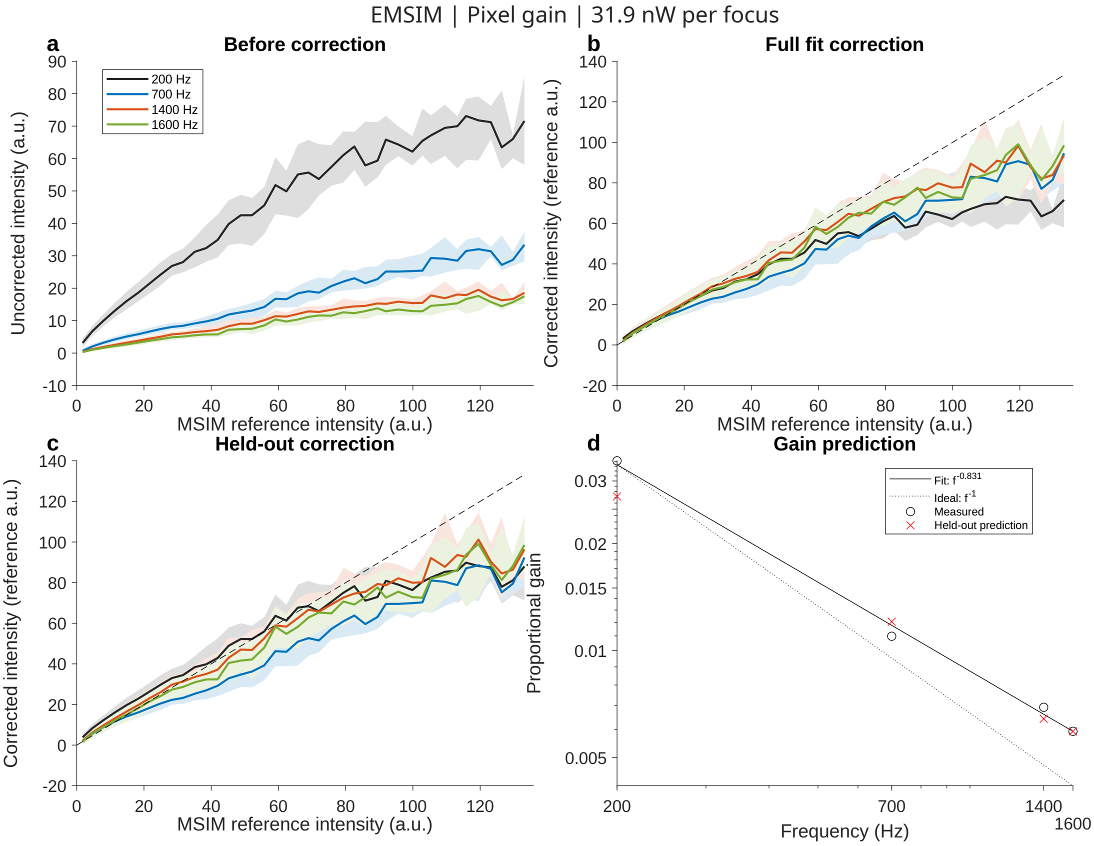


**Supplementary Fig. S9: Frequency-dependent correction: EMSIM / pixel gain.** Responses before correction (one common display scale), after full-model correction, and after leave-one-frequency-out correction; measured and predicted gains. Shading indicates the interquartile range. The identity line denotes agreement with the reference. The inverse-frequency curve uses the full-fit baseline.

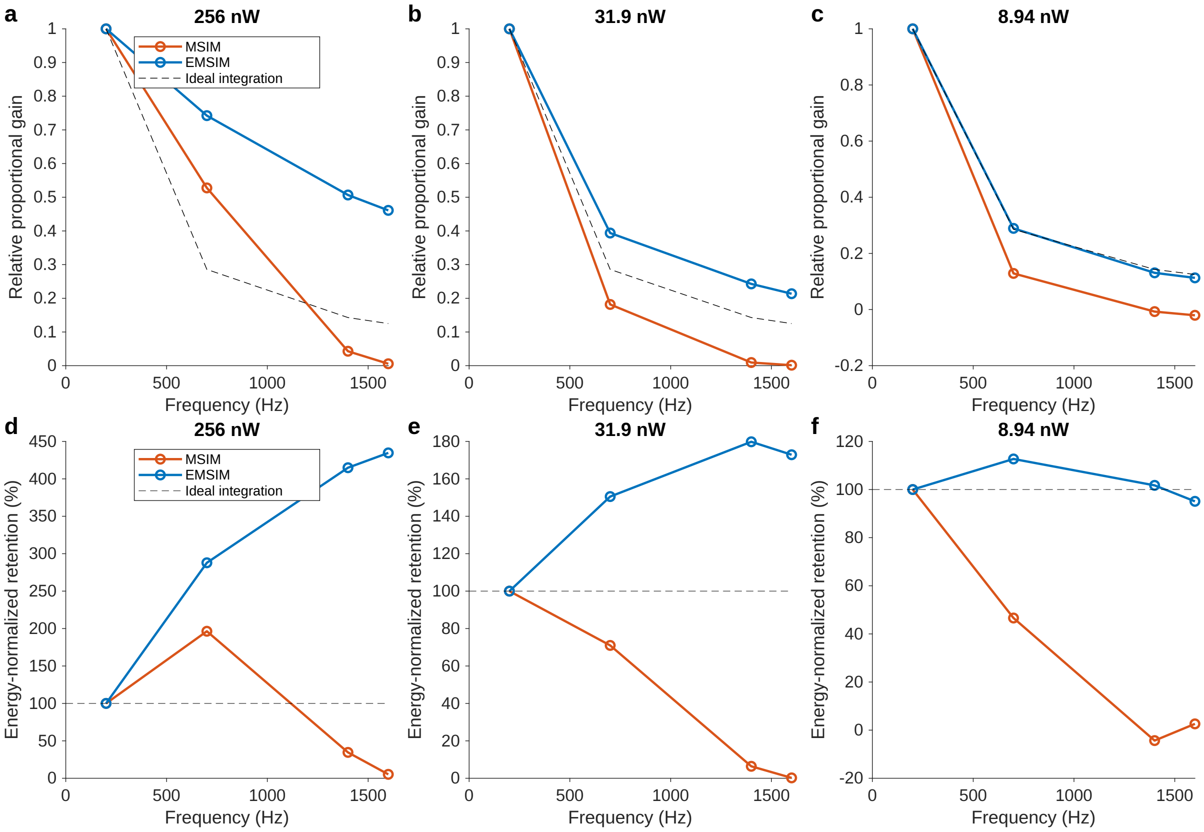


**Supplementary Fig. S10: Relative proportional gain and energy-normalized signal retention.** Top: proportional median gain relative to 200 Hz. Bottom: relative signal retention multiplied by $f/f_0$, equivalent to division by the relative incident radiant exposure at fixed excitation power under continuous illumination. The ideal integration references are descriptive comparators, not photon-efficiency measurements.

### 15 Interpretation and limitations

The results distinguish three properties: preservation of relative intensities, retention of reconstructed signal amplitude, and predictability of frequency-dependent gain. At intermediate excitation power, including a radiant exposure of 25.2 mJ $cm^{-2}$ per reconstructed image at 1,600 Hz, EMSIM combines favorable median proportionality and local intensity correspondence with a gain that can be predicted across the four tested frequencies. However, the 3% gain deviation does not imply 3% fluorescence intensity accuracy. The residual pixel errors remain substantial.

The analysis is restricted to one field of view and a common MSIM reference. The four frequency folds are not independent biological replicates, and the 200 Hz prediction is an extrapolation from higher frequencies. No calibration transfer across excitation powers, samples, backgrounds or event-camera bias settings is established. The anomalous MSIM retention at 700 Hz at the highest power is retained as measured; no saturation mechanism is inferred from this point alone. Independent reference acquisitions and repeated measurements are needed to establish calibration reproducibility.

### 16 Raw data volume comparison

In addition to fluorescence intensity fidelity and signal retention, we compared the recorded EMSIM data volumes with the theoretical MSIM data volume across the 12 acquisition conditions presented in Figs. 2 and 3 of the main manuscript.

Unlike conventional frame-based detection, which records pixel intensity values at each scanning position, event-based detection asynchronously records localized intensity changes. Consequently, the raw data volume generated by EMSIM depends on the number of detected events rather than solely on the number of scanning positions and detector pixels.

A complete 8-bit MSIM acquisition comprising 400 frames of $1280 \times 720$ pixels corresponds to 368.64 MB (approximately 369 MB, with 1 MB = $10^6$ bytes), excluding file-format overhead. The EMSIM data volumes were measured directly from the native event acquisition files prior to reconstruction. Each acquisition corresponds to one complete 400-position scanning sequence.

The estimated data volume reduction factor was defined as

$$R_{\mathrm{data}}(P, f) = \frac{V_{\mathrm{MSIM}}}{V_{\mathrm{EMSIM}}(P, f)}, \tag{36}$$

where $V_{\mathrm{MSIM}}$ and $V_{\mathrm{EMSIM}}$ denote the calculated conventional MSIM data volume and the recorded EMSIM file size, respectively.

**Supplementary Table S4: Comparison of EMSIM and conventional MSIM data volumes.** Reduction factors were calculated using the theoretical MSIM data volume of 368.64 MB per complete scanning sequence and the recorded EMSIM file sizes.

| Power per focus (nW) | Frequency (Hz) | EMSIM recorded (MB) | MSIM calculated (MB) | Reduction factor |
| --- | --- | --- | --- | --- |
| 256 | 200 | 95 | 369 | 3.9 |
| | 700 | 29 | 369 | 12.7 |
| | 1400 | 15 | 369 | 24.6 |
| | 1600 | 13 | 369 | 28.4 |
| 31.9 | 200 | 91 | 369 | 4.1 |
| | 700 | 26 | 369 | 14.2 |
| | 1400 | 13 | 369 | 28.4 |
| | 1600 | 11 | 369 | 33.5 |
| 8.94 | 200 | 89 | 369 | 4.1 |
| | 700 | 25 | 369 | 14.7 |
| | 1400 | 13 | 369 | 28.4 |
| | 1600 | 12 | 369 | 30.7 |

As shown in Supplementary Table S4, the theoretical MSIM data volume remained constant at approximately 369 MB across the investigated acquisition conditions, whereas the recorded EMSIM data volume progressively decreased with increasing scanning frequency.

The estimated data volume reduction was approximately fourfold at 200 Hz and ranged from 28.4-fold to 33.5-fold at 1,600 Hz.

The largest reduction was obtained at an excitation power of 31.9 nW per focus and a scanning frequency of 1,600 Hz, with an EMSIM data volume of only 11 MB compared with 369 MB for conventional MSIM, corresponding to a reduction of approximately 97%.

This acquisition condition also combines favorable structural fidelity, approximately proportional fluorescence intensity encoding, and signal retention above the ideal temporal integration benchmark.

These results highlight the potential of event-based detection to substantially reduce data storage requirements at high scanning frequencies. The estimated reduction factors remain dependent on the specimen, acquisition conditions, detector settings, and data encoding.

### 17 Conclusion

EMSIM exhibits acquisition-dependent intensity compression and relative intensity fidelity. At 31.9 nW per focus, median-based frequency correction improves agreement of median responses across the tested frequencies, while pixel-based correction reduces local residual errors. These findings support the feasibility of within-image intensity fidelity and across-acquisition intensity consistency under the investigated conditions without establishing absolute radiometric accuracy or a universal quantitative operating regime.

Furthermore, event-based detection reduces data volume by an estimated factor of 3.9–33.5 relative to frame-based acquisition across the investigated conditions, with the largest reduction obtained at 31.9 nW per focus and 1,600 Hz.
