## Supplementary Note 3 for "Event-based multifocal structured illumination microscopy for accelerated low-power fluorescence imaging"

### Computational reconstruction of event-based multifocal fluorescence images

Event-based multifocal structured illumination microscopy for accelerated low-power fluorescence imaging

#### 1 Objective and reconstruction principle

The objective of this supplementary note is to demonstrate that the computational reconstruction strategies underlying multifocal structured illumination microscopy (MSIM) remain applicable when fluorescence is recorded using an event camera.

An equivalent sequence of reconstruction operations was applied to conventional MSIM and EMSIM: digital pinholing, pixel reassignment, summation over scanning positions, and Richardson–Lucy (RL) deconvolution. The principal difference between the two modalities lies in the representation of the recorded fluorescence signal before reconstruction (Fig. S11).

The complete reconstruction pipeline is illustrated here using fluorescent beads. For all reconstructed MSIM and EMSIM images presented in the main manuscript, reconstruction was based on digital pinholing and summation without pixel reassignment or Richardson–Lucy deconvolution. These additional processing steps were applied only to the bead experiment presented here.

#### 2 Representation of the recorded signal

Let $k$ denote the scanning position and $\mathbf{r}$ the spatial coordinate in the detection plane. For conventional MSIM, $D_k^{\mathrm{MSIM}}(\mathbf{r})$ represents the recorded fluorescence signal integrated over the corresponding camera exposure. As described in Supplementary Note 1, the effective integration time can be shorter than the scanning period because of acquisition overhead.

For EMSIM, the raw data consist of asynchronous positive and negative events generated by local changes in logarithmic intensity. Events were accumulated over successive temporal intervals synchronized with the scanning positions. The duration of each accumulation interval corresponds to the scanning period, $T_{\mathrm{scan}} = 1/f_{\mathrm{scan}}$.

The positive-event count representation associated with each scanning position can be expressed as

$$D_k^{\mathrm{EMSIM}}(\mathbf{r}) = \sum_{i:\, t_i \in \mathcal{T}_k,\, p_i = +1} \delta_{\mathbf{r},\mathbf{r}_i}, \tag{S3.1}$$

where $\mathcal{T}_k$ denotes the temporal interval associated with scanning position $k$, $t_i$ is the event timestamp, $p_i$ is the event polarity, $\mathbf{r}_i$ is the detector pixel coordinate, and $\delta$ is the discrete spatial indicator.

The accumulation interval is not a camera exposure in the conventional integrating-detector sense. Event counts encode intensity changes rather than integrated photon flux. Under continuous illumination, the spatially averaged radiant exposure per reconstructed image is

$$H = \frac{P_{\mathrm{focus}} N_{\mathrm{scan}}}{f_{\mathrm{scan}} A_{\mathrm{cell}}}, \tag{S3.2}$$

where $A_{\text{cell}}$ is the area of a unit cell of the excitation lattice and $N_{\text{scan}}$ is the number of scanning positions. This quantity is determined by the illumination and scanning conditions, not by the detection or subsequent reconstruction operations (Supplementary Note 1).

Although both event polarities contain information about the scanned fluorescence distribution, only positive events were retained for the reconstruction presented here (Fig. S11e,f).

#### 3 Digital pinholing

For each scanning position, circular computational pinholes were centered on the corresponding excitation-focus positions in the detection plane.

Let $\mathbf{r}_{j,k}$ denote the position of focus $j$ at scanning position $k$ and $a$ the pinhole radius. The binary aperture is defined as

$$M_{j,k}(\mathbf{r}) = \begin{cases} 1, & \|\mathbf{r} - \mathbf{r}_{j,k}\| \leq a, \\ 0, & \text{otherwise.} \end{cases} \tag{S3.3}$$

The spatially filtered contribution is

$$Q_{j,k}^{(m)}(\mathbf{r}) = M_{j,k}(\mathbf{r}) D_k^{(m)}(\mathbf{r}), \tag{S3.4}$$

where $m$ denotes the detection modality.

The computational pinhole size was selected to be comparable to the measured fluorescence spot size, providing a compromise between signal collection and rejection of spatially diffuse fluorescence contributions.

With the $30\times$ objective, the measured fluorescence spot FWHM was approximately 8 pixels for the Kinetix camera (1.15 µm) and 7.13 pixels for the EVK4 camera. These widths characterize the measured fluorescence distributions rather than the excitation PSF alone. A circular digital pinhole of 8 pixels in diameter was used for both detectors with both objectives.

This spatial filtering operation provides the basis for computational optical sectioning without physical detection pinholes (Fig. S11b,f).

#### 4 Pixel reassignment and summation

Following digital pinholing, the fluorescence distributions associated with individual excitation foci were spatially reassigned toward their corresponding focus centers.

Geometrically, this operation can be expressed as

$$\mathbf{r}' = \mathbf{r}_{j,k} + \alpha(\mathbf{r} - \mathbf{r}_{j,k}), \tag{S3.5}$$

where $\alpha$ is the spatial contraction factor. The fraction of the original displacement removed by reassignment is $1 - \alpha$.

For identical Gaussian excitation and detection point spread functions (PSFs), the conventional reassignment factor is $\alpha = 0.5$. In our configuration, the illumination NA was smaller than the collection NA, resulting in broader excitation spots than expected for illumination with the full objective aperture. A spatial contraction factor of $\alpha = 0.7$ was used for the bead reconstructions, reducing the distance of each pixel from its excitation focus to 70% of its initial value. The conventional twofold resolution enhancement is not expected for this asymmetric illumination and detection configuration.

Denoting the corresponding reassignment operator by $\mathcal{R}_{j,k}^{(\alpha)}$, the reconstructed image is expressed as

$$U^{(m)}(\mathbf{r}) = \sum_k \sum_j \mathcal{R}_{j,k}^{(\alpha)} \left[ Q_{j,k}^{(m)} \right] (\mathbf{r}). \tag{S3.6}$$

For reconstructions without pixel reassignment, the reassignment operator reduces to the identity operator, corresponding to $\alpha = 1$.

The same spatial reconstruction principle can therefore be applied to both frame-based and event-based fluorescence detection (Fig. S11c,g).

#### 5 Richardson–Lucy deconvolution

For the complete bead reconstruction pipeline, the reconstructed images were subsequently processed using RL deconvolution to improve image sharpness.

For a normalized effective PSF $h$, the conventional RL update can be written as

$$X_{n+1} = X_n \left[ h^\dagger * \frac{U}{h * X_n + \epsilon} \right], \tag{S3.7}$$

where $X_n$ is the image estimate at iteration $n$, $h^\dagger$ is the spatially reflected PSF, $*$ denotes convolution, and $\epsilon$ is a numerical safeguard. Multiplication and division are element-wise.

Deconvolution was performed using Deconwolf with 10 iterations for both detection modalities. The theoretical PSF was sampled according to the effective pixel size in the sample plane.

For EMSIM, RL deconvolution was used as an image-sharpening operation without assuming a calibrated linear photon-counting response.

#### 6 Experimental demonstration using fluorescent beads

Fluorescent beads with a nominal diameter of 1 µm were imaged using both detection modalities with a 10×/0.25-NA air objective (PLN10X, Olympus/Evident). Figure S11 illustrates the successive reconstruction stages.

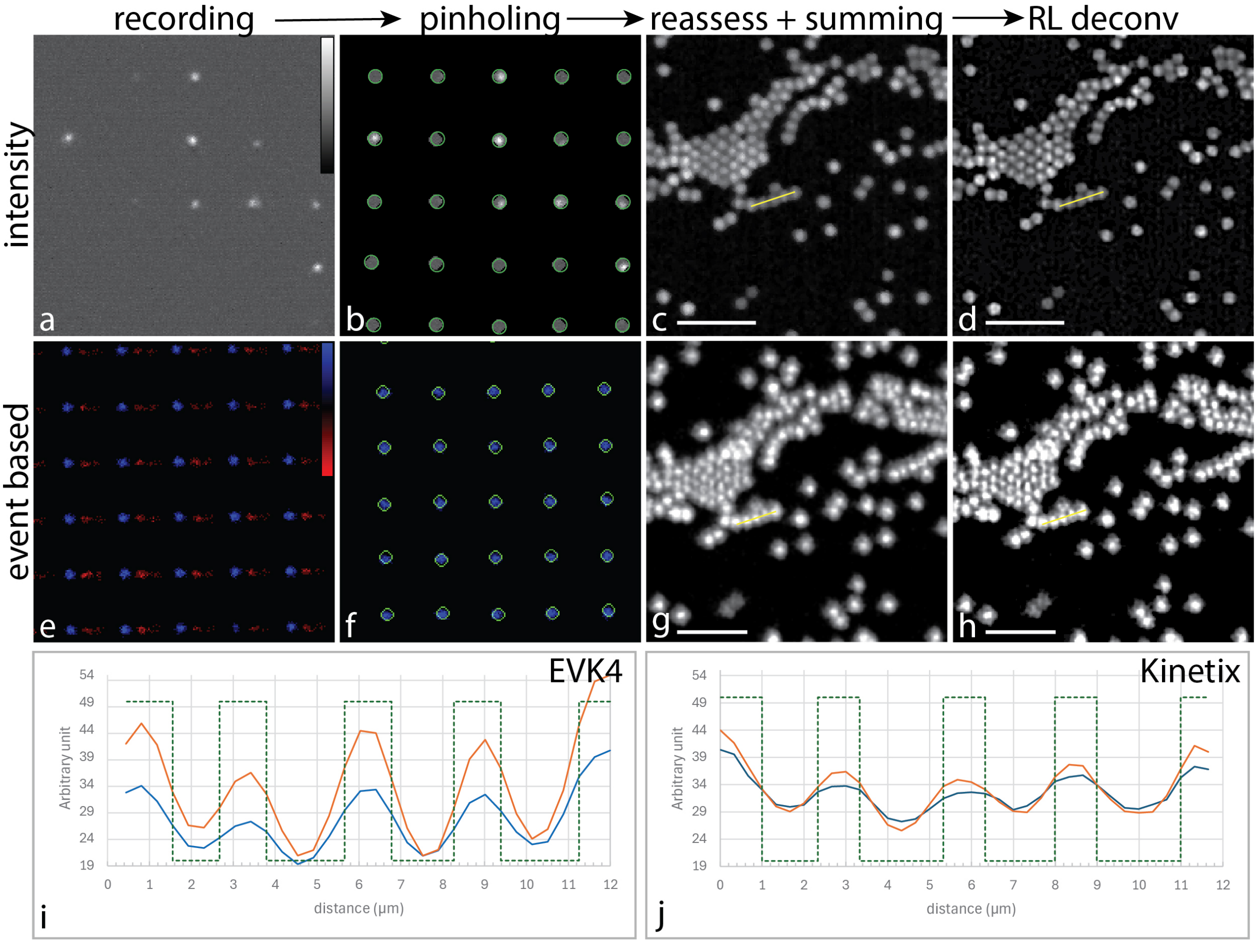


Supplementary Fig. S11: **Computational reconstruction pipeline for conventional MSIM and EMSIM.** Successive reconstruction steps applied to fluorescence images of 1 µm-diameter fluorescent beads. The upper and lower image rows correspond to frame-based and event-based detection, respectively. **(a,e)** Representative acquisitions associated with a single scanning position. The frame-based camera records integrated fluorescence intensity, whereas the event camera records positive (blue) and negative (red) intensity-change events. **(b,f)** Digital pinholing around the excitation-focus positions (green circles). Only positive events were retained for EMSIM reconstruction. **(c,g)** Reconstructed images following pixel reassignment and summation over scanning positions. **(d,h)** Images following Richardson–Lucy deconvolution. **(i,j)** Representative intensity profiles for EMSIM (EVK4) and conventional MSIM (Kinetix), respectively. Blue and orange curves correspond to the profiles before and after RL deconvolution, respectively. Yellow lines indicate the positions of the extracted profiles. Scale bars: 20 µm.

For both detection modalities, pixel reassignment and summation resolved individual fluorescent beads, and RL deconvolution improved their apparent separation and sharpness [Fig. S11(c,d,g,h)].

Following RL deconvolution, the mean peak-to-trough modulation of the three central peaks increased by factors of 1.9 and 1.6 for EMSIM and conventional MSIM, respectively [Fig. S11(i,j)], illustrating the improved discrimination of adjacent fluorescent beads in both modalities.

#### 7 Interpretation

The bead experiment demonstrates that the conventional MSIM reconstruction pipeline can be applied to event-based fluorescence data. Given the finite bead diameter and the relatively low illumination NA, the intensity profiles illustrate computational image sharpening rather than a direct measurement of the intrinsic spatial resolution.

The effectiveness of computational pinholing for optical sectioning in scattering biological specimens is further demonstrated in the main manuscript using living human retinal organoids. Dedicated reconstruction methods accounting for the event-generation process could further improve image formation.
