## Supplementary Note 4 for "Event-based multifocal structured illumination microscopy for accelerated low-power fluorescence imaging"

### Supplementary Note 4: Quantitative assessment of optical sectioning

To quantitatively assess the optical sectioning capabilities of event-based multifocal structured illumination microscopy (EMSIM), axial fluorescence intensity measurements were performed on an individual GFP-labelled photoreceptor from the human retinal organoid presented in Fig. 4 of the main manuscript. The organoid was imaged live at 37 °C and 95% relative humidity in an Okolab stage-top incubator, using $CO_2$-independent culture medium without $CO_2$ regulation. The imaging depth was defined relative to the first detectable fluorescent structure encountered when scanning from the glass bottom towards the organoid interior. This reference position ($z = 0$) was close to the glass substrate and is distinct from the peak-aligned axial coordinate used below for the fluorescence intensity profiles.

Three-dimensional image stacks were acquired using wide-field fluorescence microscopy, conventional multifocal structured illumination microscopy (MSIM), and EMSIM, with an axial sampling interval of 100 nm. The stacks comprised 400 axial planes, covering a nominal axial range of 40 µm (39.9 $\mu$m between the first and last planes). A synchronized side-by-side comparison of the three axial image stacks is provided in Supplementary Video 1.

The scanned acquisitions were performed at an excitation power of approximately 37.6 nW per focus and a scanning frequency of 100 Hz, with 400 scanning positions per reconstructed axial plane, corresponding to a nominal acquisition time of 4 s per plane, excluding axial stage motion and other overheads. Assuming continuous illumination and a square excitation lattice with a spacing of 5.63 µm, the spatially averaged radiant exposure per plane is estimated as

$$H = \frac{P_{\text{focus}} N_{\text{scan}}}{f_{\text{scan}} A_{\text{cell}}} \simeq 474 \text{ mJ}\,\text{cm}^{-2}, \tag{S1}$$

where $A_{\text{cell}}$ is the area of one excitation lattice unit cell. This estimate follows the definition introduced in Supplementary Note 1 and the power calibration convention in the Methods of the main manuscript; it does not quantify energy absorbed by the photoreceptor.

For each imaging modality, a fixed lateral region of $50 \times 50$ pixels encompassing the selected photoreceptor was analyzed throughout the axial stack. Regions were spatially registered and selected on the native sampling grids of the respective detectors, without lateral resampling; their physical dimensions therefore differ slightly between detectors. The mean fluorescence intensity over the entire region was calculated as a function of axial position:

$$\overline{I}(z) = \frac{1}{N_x N_y} \sum_{x=1}^{N_x} \sum_{y=1}^{N_y} I(x, y, z), \tag{S2}$$

where $I(x, y, z)$ denotes the image intensity at lateral coordinates $(x, y)$ and axial position $z$, with $N_x = N_y = 50$. Each point of the resulting axial intensity profile therefore corresponds to the mean intensity of all 2,500 pixels within the selected region at the corresponding axial position.

To enable direct comparison of their axial distributions, the resulting intensity profiles were independently normalized to a range of zero to one and aligned according to the position of their maximum intensity. This procedure enables comparison of axial signal confinement independently of differences in absolute signal amplitude between detection and reconstruction modalities.

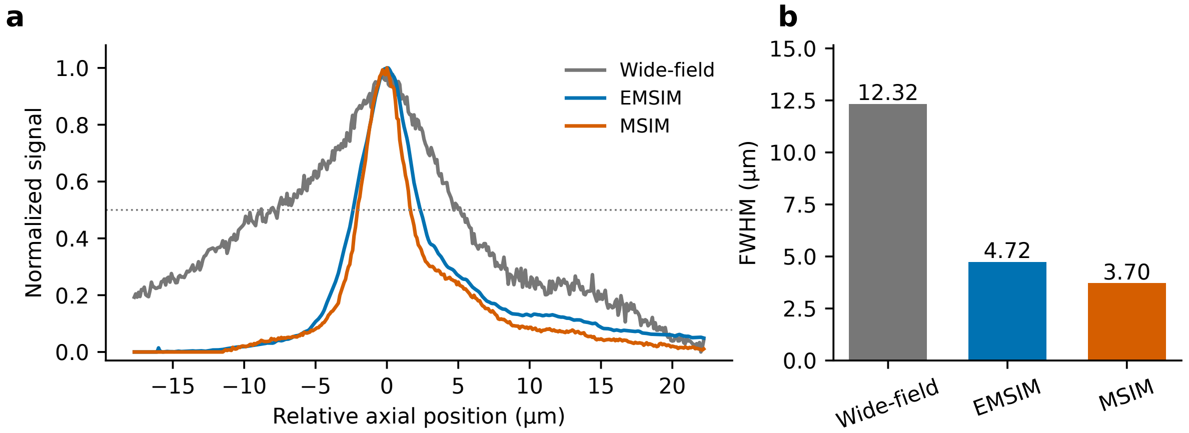



Supplementary Fig. S12: **Quantitative comparison of optical sectioning in wide-field fluorescence microscopy, conventional MSIM, and EMSIM using an individual retinal photoreceptor.** **(a)** Normalized mean fluorescence intensity as a function of axial position for an individual GFP-labelled photoreceptor from a human retinal organoid, imaged using wide-field fluorescence microscopy (gray), EMSIM (blue), and conventional MSIM (orange). Each data point represents the mean intensity over the entire $50 \times 50$-pixel region encompassing the photoreceptor at the corresponding axial position. Measurements were acquired with an axial sampling interval of 100 nm. The scanned acquisitions used 37.6 nW per focus and 100 Hz, corresponding to an estimated spatially averaged radiant exposure of 474 mJ $cm^{-2}$ per reconstructed axial plane. The axial coordinate is expressed relative to the position of maximum normalized intensity for each modality. The horizontal dotted line indicates half of the maximum normalized intensity. **(b)** Full width at half maximum (FWHM) of the corresponding axial intensity profiles, determined by linear interpolation between adjacent sampling positions. Both MSIM modalities exhibit substantially narrower axial intensity distributions than wide-field fluorescence microscopy, consistent with improved rejection of out-of-focus fluorescence at the cellular level.

The normalized axial intensity profiles are shown in Supplementary Fig. S12(a). Wide-field fluorescence microscopy exhibited a broad axial intensity distribution, reflecting the persistence of fluorescence signal from the photoreceptor when imaged away from the focal plane.

In contrast, both EMSIM and conventional MSIM exhibited substantially narrower axial intensity distributions, consistent with the rejection of out-of-focus fluorescence through computational pinholing.

To quantify this difference, the full width at half maximum (FWHM) of each normalized axial intensity profile was determined by linear interpolation between adjacent sampling positions on either side of the central peak.

The axial profile width was calculated as

$$w_{\mathrm{FWHM}} = z_+ - z_-, \tag{S3}$$

where $z_-$ and $z_+$ denote the axial coordinates of the half-maximum crossings on either side of the central peak.

The measured FWHM values were 12.32 µm, 4.72 µm, and 3.70 µm for wide-field fluorescence microscopy, EMSIM, and conventional MSIM, respectively [Supplementary Fig. S12(b)].

Relative to wide-field fluorescence microscopy, EMSIM and conventional MSIM reduced the axial profile width by 61.7% and 70.0%, respectively, corresponding to narrowing factors of 2.61 and 3.33.

Although the axial intensity profile obtained with EMSIM was approximately 27.6% broader than that obtained with conventional MSIM, both modalities substantially improved axial signal confinement compared with wide-field fluorescence microscopy.

Supplementary Table S5: Quantitative comparison of axial intensity profile widths for an individual GFP-labelled photoreceptor from a human retinal organoid, imaged using wide-field fluorescence microscopy, EMSIM, and conventional MSIM. Axial intensity profiles were obtained by spatially averaging the fluorescence intensity over the entire $50 \times 50$-pixel region encompassing the photoreceptor at each axial position. Relative FWHM values, FWHM reductions, and profile narrowing factors are expressed with respect to wide-field fluorescence microscopy.

| Metric | Wide-field | EMSIM | MSIM |
| --- | --- | --- | --- |
| Axial FWHM (µm) | 12.32 | 4.72 | 3.70 |
| Relative FWHM (%) | 100 | 38.3 | 30.0 |
| FWHM reduction (%) | – | 61.7 | 70.0 |
| Profile narrowing factor | 1.00 | 2.61 | 3.33 |

These measurements characterize the effective optical sectioning performance of the three imaging modalities at the cellular level, using an individual GFP-labelled photoreceptor as a biological test structure.

Unlike axial intensity measurements performed at an individual pixel, spatial averaging over the entire lateral region encompassing the photoreceptor reduces sensitivity to the local redistribution of fluorescence associated with defocusing. The resulting profiles characterize the variation in the overall detected or reconstructed fluorescence signal within the selected region as a function of axial position.

However, the measured axial intensity profiles depend on the three-dimensional fluorescence distribution of the photoreceptor, the optical and computational response of each imaging modality, and the finite lateral extent of the analyzed region. In particular, fluorescence spreading beyond the analyzed region at large defocus may also contribute to a reduction in mean image intensity.

Since these measurements were performed on an individual photoreceptor rather than a sub-resolution fluorescent emitter, the measured FWHM values characterize effective optical sectioning at the cellular level and should not be interpreted as direct measurements of the intrinsic axial point-spread function of the imaging system.

Furthermore, the independent normalization of the intensity profiles enables comparison of their axial distributions but does not provide a direct comparison of absolute fluorescence signal amplitudes or photon collection efficiency.

The per-plane radiant exposure does not directly describe the cumulative local exposure experienced by a cell during volumetric imaging, which depends on the axial illumination distribution and the acquisition sequence. No phototoxicity or photobleaching comparison is inferred from these data.

The reported values describe a single photoreceptor and therefore constitute a descriptive comparison rather than a statistical assessment of optical sectioning performance across multiple cells or biological specimens.

Nevertheless, the reduction in axial profile width from 12.32 µm in wide-field fluorescence microscopy to 4.72 µm in EMSIM illustrates the preservation of effective computational optical sectioning with asynchronous fluorescence detection.

Together with the fluorescent bead characterization (Supplementary Note 3) and the volumetric retinal organoid images presented in Fig. 4 of the main manuscript, these results demonstrate that event-based fluorescence detection remains compatible with pixel reassignment, deconvolution, and computational optical sectioning, despite the fundamentally different detection principles of frame-based and event-based cameras.
