## Supplementary figures and images for "Event-based multifocal structured illumination microscopy for accelerated low-power fluorescence imaging"

### Supplemental Data 1

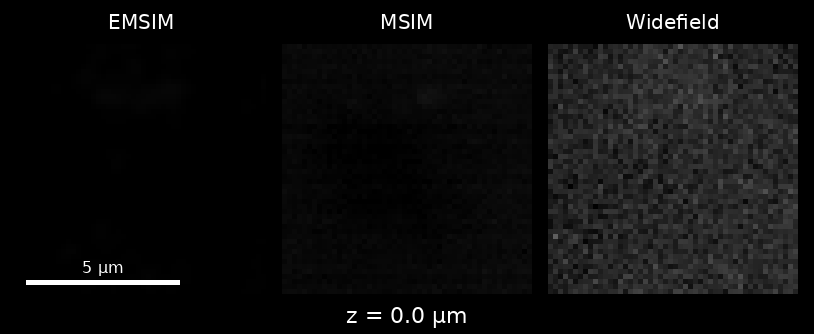
